# Evolution-Informed *De Novo* Computation-Guided Design of RBD-Based Universal Mucosal Vaccine Strategy Against SARS-CoV-2 Variants

**DOI:** 10.64898/2026.12.10.773134

**Authors:** Aparna Varma, Sandeep Yadav, Subham Yadav, Satyam Sangeet, Bikram Bhakat, Samiran Mondal, Stéphanie Longet, Stéphane Paul, Anup Mazumder, Susmita Roy, Amirul Islam Mallick

**Author notes:** **Corresponding Authors, Dr. Amirul Islam Mallick, MVSc, PhD, FRSB (UK)**, Professor, Department of Biological Sciences, Indian Institute of Science Education and Research Kolkata, Mohanpur, Nadia, West Bengal, 741246, India. Ph. 91-33-61360022-Ext 1221, **Dr. Susmita Roy,** ^e^Department of Chemical Sciences, Indian Institute of Science Education and Research Kolkata (IISER-K), Mohanpur, Nadia, PIN: 741246, West Bengal, India. Centre for Advanced Functional Materials (CAFM), Indian Institute of Science Education and Research Kolkata (IISER-K), Mohanpur, Nadia, 741246, West Bengal, India.

## Abstract

Highly transmissible respiratory viruses remain a major global health challenge, highlighting the need for effective and durable vaccine strategies. Rapid and convergent evolution of SARS-CoV-2 has reduced the effectiveness of strain-matched and ancestral vaccines against emerging variants. Here, we developed a next-generation SARS-CoV-2 receptor-binding domain (RBD)-based vaccine using the Evolutionary Pressure and Immune Constraint-Translational (EPIC-T) approach. This framework generated an evolutionarily plausible master RBD (mRBD) sequence by integrating natural mutation frequency and immune-escape propensity while preserving key B- and T-cell epitopes. Given the respiratory route of SARS-CoV-2 transmission, we employed the GRAS category lactic acid bacterium *Lactococcus* lactis as a mucosal delivery vehicle. Oronasal administration of recombinant *L. lactis* expressing mRBD induced robust local secretory IgA and systemic IgG responses. Importantly, antibodies generated against mRBD demonstrated neutralizing activity against both the ancestral Wuhan strain and the Omicron JN.1 variant. These findings highlight the potential of combining evolution-informed antigen design with mucosal vaccination to develop broadly protective, variant-resilient SARS-CoV-2 vaccines.

**Highlights:**

1. Application of the EPIC-T framework to design an evolution-informed master RBD (mRBD) antigen integrating viral mutations, immune escape, and B- and T-cell epitope preservation.
2. Engineered recombinant *Lactococcus lactis* displaying the mRBD antigen for oro-nasal delivery.
3. Demonstrated broadly protective systemic and local immune responses against variant-resilient SARS-CoV-2.

## Introduction

The Coronavirus disease 2019 (COVID-19) pandemic highlighted both the power and the limitations of modern vaccine platforms, as most formulations were developed at unprecedented speed and demonstrated strong protection against early viral lineages ^1^. However, the global spread of Severe Acute Respiratory Syndrome Coronavirus 2 (SARS-CoV-2) exerted selective pressure, accelerating viral evolution and leading to the emergence of multiple variants of concern (VOCs), including Alpha, Beta, Gamma, Delta, Omicron, and others, as well as their subvariants. Many of these variants accumulated mutations in the spike glycoprotein, particularly in the receptor-binding domain (RBD), that enhanced binding affinity to Angiotensin-Converting Enzyme 2 (ACE2) and conferred varying degrees of immune escape ^2,3^. The RBD represents a critical determinant of viral entry and is the primary target of neutralizing antibodies elicited by infection and vaccination ^4,5^. Notably, the persistent evolution of SARS-CoV-2 driven by the progressive mutation of key RBD residues, such as N501Y, L452R, E484K/A, and K417N/T, remains a major cause of immune evasion, as these mutations alter antigenicity, enhance host receptor binding, and reduce the neutralizing activity of strain-specific antibodies, thereby compromising vaccine-induced immunity ^6^. Therefore, the evolution of COVID-19 has revealed inherent limitations and vulnerabilities in single-sequence or strain-specific vaccine strategies, suggesting that reliance on a single antigenic sequence for vaccine design is both risky and potentially consequential.

To address this challenge, the present work adopts a rational, evolution-informed vaccine design approach, first targeting the RBD of VOCs (Alpha, Beta, Gamma, Delta, Omicron, BA.1, BA.2, BA.4, BA.5, BQ.1.1, XEC, KP.2.3, KP.3.1.1, and JN.1) and, secondly, incorporating mutation-informed, predictive RBD sequences to anticipate future viral evolution. Importantly, we considered adopting insights from variant-specific and escape-mutant polyclonal antibody responses to inform antigen design, thereby linking observed antibody-level immune breadth to proactive antigen engineering ^7,8^. To this end, we introduced the EPIC-T (Evolutionary Pressure and Immune Constraint-Translational) framework as a computational antigen-design platform that integrates natural mutation frequency, immune escape propensity derived from experimental datasets, and B- and T-cell epitope preservation under explicit constraints. Employing the EPIC-T framework, we designed a synthetic yet biologically plausible mutation-informed master RBD (mRBD) sequence that occupies an evolutionarily accessible region of antigenic space.

However, the successful translation of computationally optimized antigens into effective vaccines requires their integration into a rational and clinically translatable delivery platform. In this context, mucosal vaccination, particularly via the respiratory route, offers a strategic advantage by eliciting localized immune responses at the primary portal of SARS-CoV-2 entry. Such responses may complement systemic immunity and contribute to enhanced protection against viral infection, transmission, and disease progression. Based on this rationale, the mRBD sequence was expressed using a modified second-generation, GRAS category lactic acid bacterial (LAB) vector and the nisin-inducible controlled expression (NICE) system to generate recombinant *Lactococcus lactis* (r*L. lactis*) displaying the mRBD protein on its surface. *L. lactis*, known for its established safety profile and GRAS status. As a mucosal vaccine delivery platform, *L. lactis* offers several potential advantages, including its ability to display heterologous antigens on the bacterial surface and to induce both local mucosal and systemic immune responses, potentially without the requirement for exogenous adjuvants ^9,10^.

To evaluate the immunogenic potential of bioengineered live *L. lactis* expressing the mRBD protein on its surface, we first conducted *in vitro* studies, followed by *in vivo* mucosal vaccination in a murine model. The vaccine was administered via oral and intranasal routes to engage both gastrointestinal and upper respiratory tract mucosal immune compartments and elicit localized and systemic immune responses at sites relevant to SARS-CoV-2 infection.

Analysis of antigen-specific antibody and cellular responses confirmed that mucosal immunization with r*L. lactis* expressing the mRBD elicits robust immune responses in both systemic circulation and mucosal compartments, including the intestine and upper respiratory tract. Furthermore, functional evaluation of immune sera (containing IgG) and tracheal or intestinal lavages (containing secretory IgA) revealed effective neutralization of both the primary (Wuhan) and Omicron variants of SARS-CoV-2, supporting the biological relevance of the mutation-informed antigen design in providing broad immunoprotection.

In conclusion, we highlight the critical need for flexible, multimodal preparedness strategies that can adapt to rapid viral evolution, supply chain disruptions, and diverse deployment contexts, providing a robust conceptual and experimental framework for controlling current and future respiratory virus outbreaks through immunological interventions.

## Materials and Methods

### Cells, bacterial strains and viruses

Human embryonic kidney cell line (HEK293T) cells were kindly provided by Prof. Arnab Gupta, IISER Kolkata, and HEK293T-ACE-2 cells and VeroE6 TMPRSS2 T2A ACE2 were procured from BEI resources, NIAID, USA. The cells were grown and maintained in DMEM (Gibco, USA) at 37 °C under 5 % CO_2_, supplemented with 10 % fetal bovine serum (FBS, Gibco, USA) and 1 % penicillin and streptomycin (P/S, Thermo Scientific, USA). All *Escherichia coli* (*E. coli*) strains, such as DH5α, Top10, and Rosetta 2 (DE3), were cultured in LB broth (HiMedia, India) at 37 °C under shaking conditions. The media was supplemented with necessary antibiotics as required. The *L. lactis* strain *sps. cremoris* (NZ9000) was cultured in M17 broth (HiMedia, India) at 30 °C, supplemented with 0.5 (w/v) glucose, under static conditions. Recombinant NZ9000 cultures were supplemented with 20 μg/mL of Chloramphenicol.

SARS-CoV-2 Wuhan-Hu-1 virus and isolate hCoV-19/USA/New York/PV96109/2023 (Lineage JN.1; Omicron Variant (BEI Resources, Cat. No. NR-59693) were propagated in VeroE6 TMPRSS2 T2A ACE2 cells in DMEM containing non-essential amino acids, 2 mM L-glutamine, 1 mM sodium pyruvate and 1.5 g/L of sodium bicarbonate supplemented with 2% fetal bovine serum for 3 to 5 days at 37°C and 5% CO_2._ The infectivity titer of the grown viruses was determined by calculating the 50% Tissue Culture Infectious Dose (TCID50/mL) in VeroE6 TMPRSS2 T2A ACE2 cells. Details of the vectors, bacterial and viral strains used in the study are presented in **Table S1**.

### Cloning, expression, and purification of RBD proteins

The full-length wild-type (WT) RBD sequence was PCR-amplified from the RBD pcDNA 3.1 vector obtained from BEI Resources, NIAID, USA. The sequence was then cloned into the pGEX vector with a C-terminal GST tag using the primers WT RBD_GST_FP: CGGGATCCGCCACCATGGGCATCC and WT RBD_GST_RP: ATGCGGCCGCTCATGTGCTCTTCTTGG and sequence-verified using Sanger sequencing **(Fig. 1 Panel A)**. The details of the cloning, expression and purification are provided in the supplementary file.

**Figure 1.**
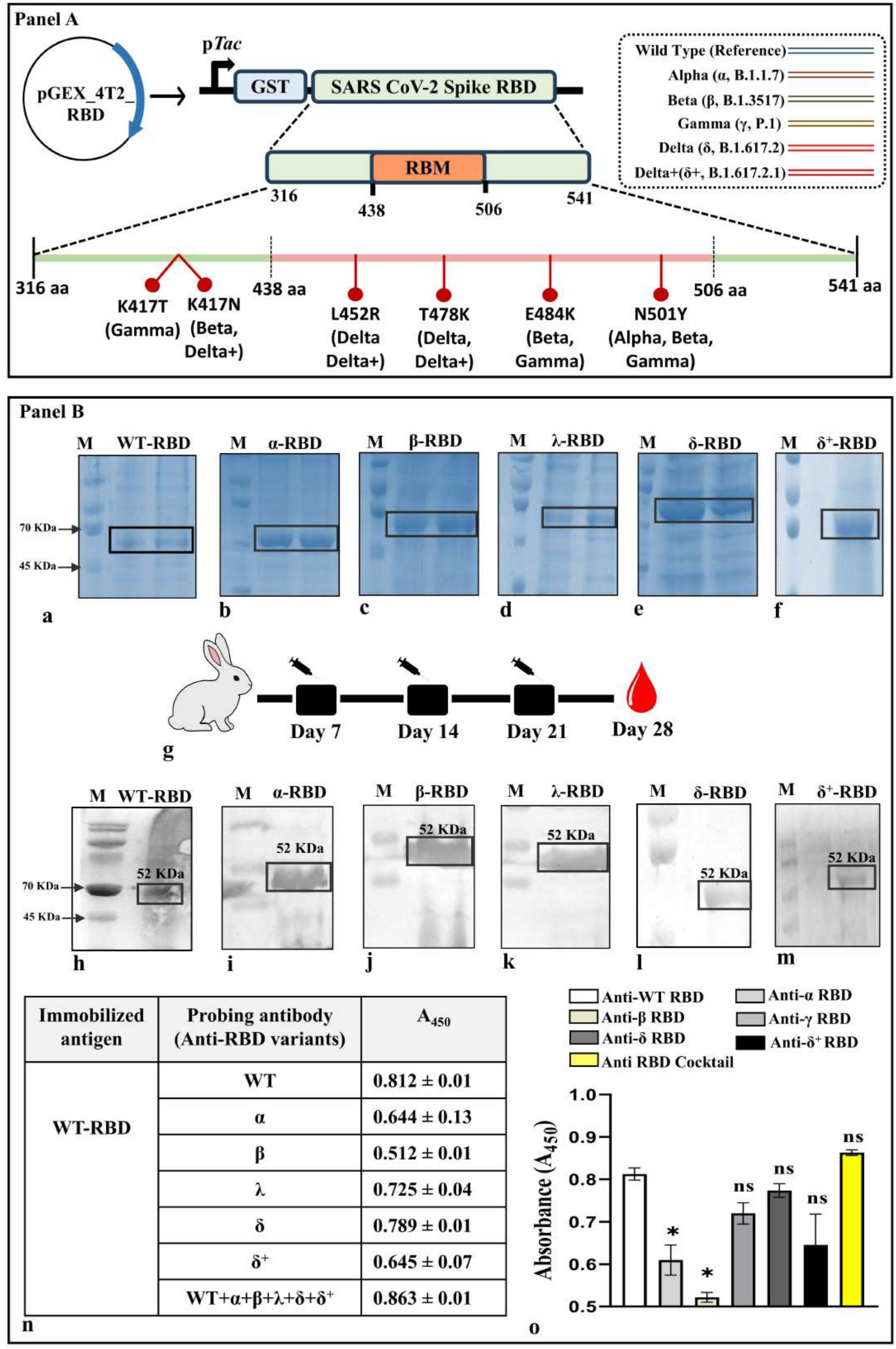
**Panel A: Schematic showing the generation of SARS-CoV-2 RBD variants.** The WT RBD sequence was amplified from the RBD pcDNA 3.1 (-) plasmid and cloned into the pGEX expression vector, followed by site-directed mutagenesis (SDM) to introduce lineage-defining substitutions of WT RBD corresponding to major variants (α, β, γ, δ, and δ^+^) of SARS-CoV-2. **Panel B: Cloning, expression, purification, and functional assessment of SARS-CoV-2 RBD variants**. RBD gene constructs (∼669 bp) corresponding to different variants were amplified from the recombinant RBD pcDNA 3.1 plasmid, followed by cloning into the pGEX expression vector and transformed into E. coli Rosetta 2 (DE3) cells. Protein expression was induced by IPTG (1 mM) and purified by affinity chromatography using GST beads. Purified protein resolved at ∼52 kDa on an SDS-PAGE gel confirmed the size and purity of the target proteins: WT RBD **(a)**, Alpha (α) variant RBD **(b)** Beta (β) variant RBD **(c)**, Gamma (γ) variant RBD **(d)**, Delta (δ) variant RBD **(e)** and Delta-plus (δ^+^) variant RBD **(f)**. Immunisation schedule of New Zealand white rabbits for raising hyperimmune sera against each recombinant RBD variant **(g)**. The immunoreactivity of the recombinant RBD proteins was evaluated by Western blot analysis and confirmed by specific bands with the corresponding hyperimmune sera, showing a distinct band at ∼52 kDa **(h-m)**. The cross-reactivity of hyperimmune sera raised against each RBD variant (either individually or as an antibody cocktail) was evaluated against recombinant WT RBD by indirect ELISA, using WT RBD as the coating antigen. The sera exhibited varying degrees of binding, confirming their cross-reactive immunoreactivity (**n**,**o)**. Statistical significance is indicated (*p ≤ 0.05, **p ≤ 0.01, ***p ≤ 0.001; ns, not significant).

### Site-directed mutagenesis to generate the RBD variants

To generate the RBD variants, site-directed mutagenesis (SDM) was performed to create each variant (namely, Alpha (α), Beta (β), Gamma (γ), Delta (δ), and Delta plus (δ^+^) ). Briefly, the required residue changes were annotated on the WT RBD plasmid map, and overlapping primers were designed to incorporate these changes into the sequence. Details of the residue changes and the corresponding primer sets are provided in **Table S2**. These primers were used to amplify the full-length plasmid using Q5 High-fidelity DNA polymerase according to the manufacturer’s protocol, followed by PCR purification and subsequent DpnI digestion for 2 h. The DpnI-treated mixture was directly transformed into cloning *E. coli* DH5α strains. Sanger sequencing was performed after each such SDM cycle to verify the required substitution of the residues. Each of these proteins, generated sequentially, was then cloned separately into Rosetta2 DE3 host *E. coli* cells for protein expression and purification, as previously described^44^. To confirm the immunoreactivity of the RBD variants, hyperimmune sera were raised in New Zealand White rabbits according to previously published protocols with slight modifications ^45,46^ **(Fig. 1 Panel B: g)**. The details of immunization and sample collection are provided in the **supplementary file**.

### Evaluation of the immunoreactivity and cross-reactivity of recombinant RBD proteins

The immunoreactivity of purified WT and variant RBD proteins was confirmed by Western blot analysis using the corresponding rabbit hyperimmune sera as the primary antibody and HRP-conjugated goat anti-rabbit IgG as the secondary antibody. Cross-reactivity of the RBD-variant-specific hyperimmune sera was evaluated by indirect ELISA using purified recombinant WT RBD as the capture antigen. Microplates were coated overnight at 4 °C with recombinant WT RBD (100 ng/well) in carbonate-bicarbonate buffer (pH 9.6), blocked with 5% BSA in 1x PBST, and incubated with rabbit hyperimmune sera raised against WT, α, β, γ, δ, or δ^+^ RBD proteins, either individually or as a polyclonal antibody cocktail (generated by taking an equimolar ratio of the individual antibodies). Bound antibodies were detected using HRP-conjugated goat anti-rabbit IgG antibody and visualized with a standard TMB substrate. Absorbance was measured at 450 nm using a microplate reader to determine the cross-reactive binding of each hyperimmune serum to the WT RBD.

### Generation of Spike-pseudotyped lentivirus (Spike_LV_)

To assess the *in vitro* neutralizing ability of the anti-RBD antibodies, we generated SARS-CoV-2 Spike-pseudotyped lentivirus (Spike_LV_) particles using the Spike-pseudotyped lentivirus kit (BEI Resources, NIAID, USA) according to the standard transfection method using Lipofectamine 3000 (Thermofisher Scientific) as described in the manufacturer’s protocol with slight modifications **(Fig. 2 Panel A)** ^47^. Briefly, the lentiviral plasmids were mixed at the following ratios: 2 μg Spike, 1 μg Luc/ZsGreen, 1 μg Env, 1 μg Pol, 1 μg Tat, and 1 μg Rev, for a total of approximately 7-9 μg of DNA. The plasmid DNA mix was then carefully mixed with P3000 reagent in a 1:3 ratio (∼27 μL) and brought to a final volume of 250 μL with Opti-MEM media.

**Figure 2.**
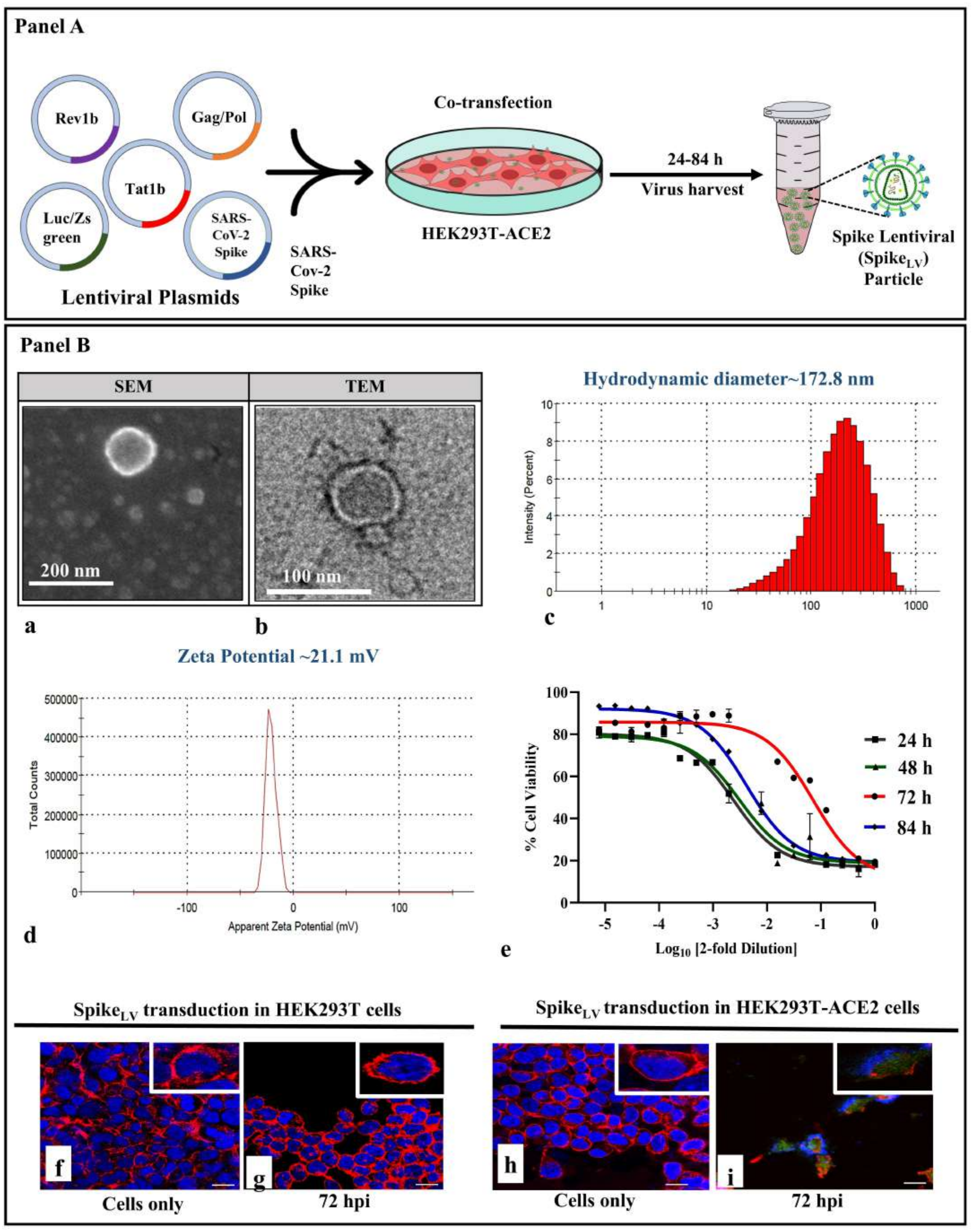
**Panel A: Experimental outline representing the generation of pseudotyped Spike_LV_ expressing the SARS-CoV-2 Spike protein.** Confluent monolayers of HEK293T cells were co-transfected with five plasmids encoding the SARS-CoV-2 (Wuhan-Hu-1) Spike glycoprotein and other lentiviral packaging components (Gag/Pol, Tat, Rev) and a reporter construct (Luc/ZsGreen) to enable intracellular assembly and release of replication-inefficient pseudotyped viral particles (Spike_LV_) into the culture supernatant. The supernatant was collected up to 84 h post-transfection, centrifuged at 1500 xg to remove cell debris, and then passed through a 0.45 μm syringe filter before being aliquoted and stored at -80 °C for future use. **Panel B:** Morphological analysis of harvested purified Spike_LV_ particles by scanning electron microscopy (SEM) **(a)** and transmission electron microscopy (TEM) **(b)**, showing spherical enveloped particles with a unimodal size distribution (mean hydrodynamic diameter of ∼172.8 nm) **(c)** and net negative surface charge (ζ potential ∼21 mV) **(d)**, indicative of colloidal stability and minimal aggregation of Spike_LV_ particles under physiological conditions. Infectivity titre of the harvested Spike_LV_ particles over a period of 24-84 h was confirmed by TCID_50_ assay, showing peak infectivity at 72 h post-transfection **(e)**. Functional competence of Spike_LV_ particles was validated by *in vitro* transduction of 100 TCID_50_ Spike_LV_ in HEK293T cells **(f, g)** and ACE2-expressing HEK293T cells (HEK293T-ACE2)**(h-i)**. Confocal microscopy images showing expression of the reporter gene (ZsGreen) at 72 h post-infection in HEK293T-ACE2 cells exhibiting a strong fluorescence signal, indicating efficient Spike-mediated viral entry and intracellular accumulation, whereas parental HEK293T (lacking ACE2 expression) showed no fluorescence signal, confirming ACE2-dependent viral entry.

In a separate tube, 27 μL of Lipofectamine 3000 reagent and Opti-MEM media were combined to a total volume of 250 μL. Now, the contents of the DNA mix tube were carefully added to the tube containing the diluted Lipofectamine 3000 reagent and incubated in the dark for 20-30 min at RT before being added to the serum-deprived HEK293T cells (serum deprivation was performed in OptiMEM medium for ∼1 h). The cells were incubated for 6 h before the medium was replaced with fresh OptiMEM. The fresh medium was then incubated for ∼18 h before performing the first harvest. For the harvest, the culture supernatant was centrifuged at 2000 rpm, and then passed through a 0.45 μm syringe filter before being aliquoted and stored at -80°C for future use. This process was continued every 24 h for 3-4 days. The infectious titer (50% Tissue Culture Infectious Dose-TCID_50_) of the lentiviral particles generated (SARS-CoV-2 Spike_LV_) was determined as per published methods using the standard TCID_50_ assay with HEK293T-ACE2 cells ^48,49^. Infectious titers were expressed as TCID_50_ per milliliter and used to normalize viral input for downstream neutralization assays.

### Morphological and biophysical characterization of Spike_LV_ particles

#### Mean hydrodynamic diameter and surface charge of Spike_LV_ particles

To determine the size and surface charge of the virus, the hydrodynamic diameter and surface charge of Spike_LV_ particles were analysed using dynamic light scattering (DLS) and zeta potential measurements (Malvern Zetasizer Nano ZS instrument). Viral samples were diluted in sterile, filtered 1x PBS to minimize multiple scattering effects. The measurements were taken at room temperature using a particle size analyzer equipped with a backscattering detector. Zeta potential was measured using electrophoretic light scattering, with values reported as mean ± standard deviation from multiple independent runs. The particle concentration of Spike_LV_ was next quantified using NanoSight Pro nanoparticle tracking analysis (NTA; Malvern Panalytical) with the manufacturer’s software to calculate the hydrodynamic diameter (via the Stokes-Einstein equation).

#### Electron Microscopy

The surface morphology of Spike_LV_ particles was examined by scanning electron microscopy (SEM) as per the method described previously, with appropriate accelerating voltages under high-vacuum conditions using the Supra 55 Carl Zeiss scanning electron microscope (Carl ZEISS, Germany) ^50^.

For TEM analysis, fixed samples were drop-cast onto carbon-coated copper grids and allowed to adsorb. Excess sample was removed, and grids were negatively stained using uranyl acetate or phosphotungstic acid to enhance contrast. Imaging was performed at high accelerating voltage using a JEOL JEM-2100 Plus LaB6 electron microscope (Japan) ^50,51^. Together, SEM and TEM analyses confirmed the surface morphology, ultrastructural features, and overall structural consistency of Spike_LV_ particles with lentiviral pseudotypes.

#### *In vitro* neutralization of pseudotyped Spike_LV_ using anti-RBD antibodies

To evaluate the cross-neutralization efficacy of Spike_LV_ by anti-RBD antibodies, a pseudovirus neutralization assay (PVNA) was performed. Polyclonal anti-RBD antibodies generated against the α, β, γ, δ, and δ+ variants were used for the study. Briefly, Spike_LV_ pseudovirus (100 TCID_50_) was incubated with the respective antibodies at a 1:1000 dilution at 37 °C for 1 h. The antibody-treated pseudovirus preparations were subsequently added to confluent monolayers of HEK293T-ACE2 cells seeded in 12-well plates. Residual pseudoviral infectivity following antibody treatment was evaluated using complementary readouts, including microscopic assessment of cytopathic effects (CPE), MTT-based cell viability assay, quantitative real-time RT-PCR (qRT-PCR) for RBD gene copy number, and confocal microscopy/indirect immunofluorescence assay (IFA) to assess pseudovirus-associated RBD expression **(Fig. 3 Panel A)** ^52^.

**Figure 3.**
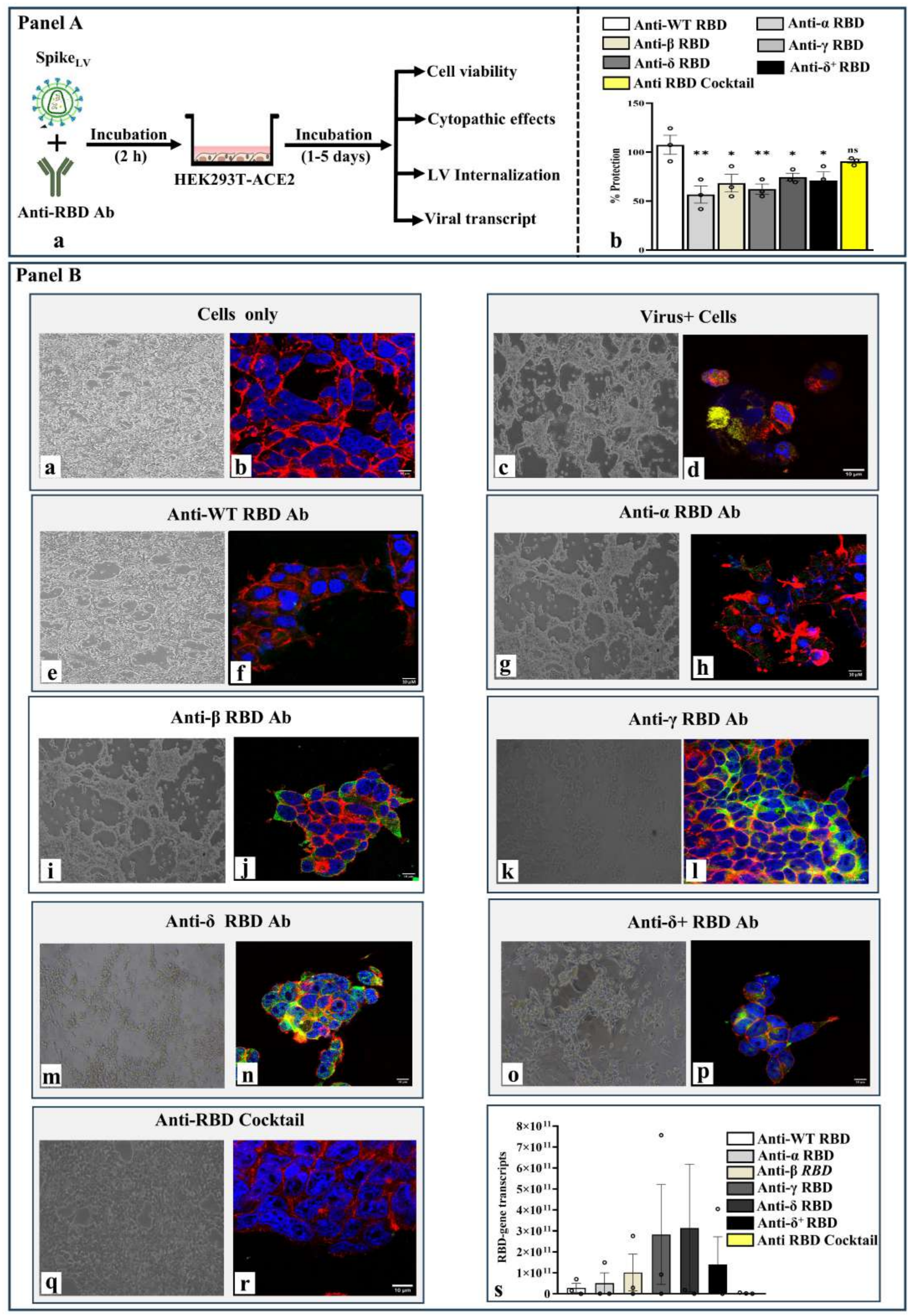
**Panel A: *In vitro* neutralization of pseudotyped Spike_LV_ expressing SARS-CoV-2-Spike by variant-specific polyclonal antibodies.** Schematic of Spike_LV_ neutralization assay (PVNA) **(a)**. Spike_LV_ (100 TCID_50_/mL) was incubated with variant-specific anti-RBD antibodies and then infected into HEK293T-ACE2 cells under standard culture conditions (37 °C, 5% CO_2_) for 1-5 days. Neutralizing ability of respective antibodies (alone or as a cocktail) was assessed using multiple readouts, including cell cytopathic effects (CPEs), percentage cell viability (MTT assay), quantification of viral RBD transcript levels (RT-qPCR), and intracellular viral accumulation by IFA followed by confocal microscopy. Quantitative analysis of percentage protection conferred by individual variant-specific anti-RBD antibodies and the antibody cocktail (anti-RBD-pAb-C) following Spike_LV_ infection **(b)**. Data represent cell viability (>50%) relative to the virus control, with the highest level of protection (∼100%) observed with the anti-WT RBD and anti-RBD cocktail antibodies. **Panel B**: Brightfield and confocal microscopy images of cells infected with Spike_LV_ particles after neutralization with RBD variant antibodies. Brightfield images revealed varying degrees of CPE in infected HEK293T-ACE2 cells **(a-o)**. The highest level of cell viability was observed in cells infected with Spike_LV_ particles pre-incubated with the anti-RBD antibody cocktail, indicating the most effective neutralization of viral entry **(q)**. A similar trend was observed in the confocal microscopy images, which showed significantly lower fluorescence signals in the anti-WT RBD **(f)** and anti-RBD antibody cocktail group **(r)**. These groups also exhibited the greatest preservation of normal cellular morphology, indicating effective inhibition of Spike_LV_ infection. Scale bars: 10 µM. Quantitative RT-qPCR analysis of intracellular RBD gene transcript numbers following neutralisation of Spike_LV_ **(s)**. Viral transcript levels were significantly reduced in antibody-treated groups compared with the virus control (Spike_LV_-infected cells in the absence of neutralising antibodies), with the anti-RBD polyclonal antibody cocktail demonstrating maximum reduction of viral transcripts, approaching the levels observed in the uninfected cell control. Statistical significance is indicated (*p ≤ 0.05, **p ≤ 0.01, ***p ≤ 0.001; ns, not significant).

Pseudovirus-induced CPE was monitored microscopically in infected HEK293T-ACE2 cells for up to 4-5 days post-infection. Cell viability and antibody-mediated neutralization were quantified using the standard MTT assay, as previously described ^46,53^. Neutralization efficiency was determined based on the reduction in virus-induced cytopathic changes and the corresponding increase in cell viability in antibody-treated groups compared with the virus-only control. To quantify residual pseudoviral infection, total RNA was extracted from infected HEK293T-ACE2 cells at 24 h post-infection using TRIzol reagent, followed by qRT-PCR targeting the RBD gene according to previously published protocols ^44,54^. The primer sequences used for amplification are provided in **Table S3**.

Pseudovirus infection and antibody-mediated neutralization were further evaluated by confocal microscopy at 4-5 days post-infection based on ZsGreen reporter expression in HEK293T-ACE2 cells using a Leica TCS confocal microscope. Where applicable, indirect immunofluorescence assay (IFA) was performed to detect RBD protein expression in infected cells.

### Computational identification and optimization of master RBD sequence (mRBD) with EPIC-T Framework

#### Data collection and preprocessing for computational analysis of RBD variants

The study utilized a comprehensive dataset of SARS-CoV-2 Spike protein sequences, comprising 14 variants (Alpha, Beta, Gamma, Delta, Omicron, BA.1, BA.2, BA.4, BA.5, BQ.1.1, XEC, KP.2.3, KP.3.1.1, and JN.1; **Table S4**), totaling 2,67,971 surface glycoprotein sequences, to generate a “master sequence” for the RBD. Sequences were retrieved from the NCBI Virus Database (as of Feb 2025) and aligned using Multiple Sequence Alignment (MSA) with MAFFT to ensure positional correspondence across variants ^55^. The RBD region (residues 319-541) was extracted based on the reference sequence (Wuhan-Hu-1, GenBank accession NC_045512.2). Preprocessing of the sequences was performed using the in-house EVOLVE server (https://evolve-iiserkol.com/), which involved removing sequences with more than 10 % gaps or ambiguous residues, resulting in a final dataset of 12,987 sequences ^56^. The parameter calculations are as follows:

#### Mutational Probability

Mutational probability (P_m_) was calculated for each residue position (i) in the RBD to quantify mutation frequency across variants. This was derived from the Multiple Sequence Alignment (MSA) data as:

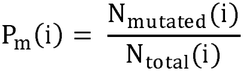

where N_mutated_(i) is the number of sequences with a mutation at position (i) relative to the reference, and N_total_(i) is the total number of aligned sequences at that position. The normalised mutational probability 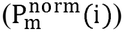 was then obtained via Min-Max scaling as follows:

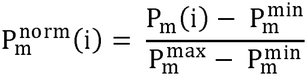

where 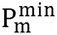 and 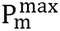 are the minimum and maximum mutational probabilities across all residues. A threshold of 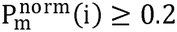 was established to identify residues for potential modification, balancing the capture of moderately evolving sites with the risk of over-selecting highly conserved regions.

#### Escape Probability

Escape probability (P_e_) quantifies the probability of a residue mutation that could likely be associated with immune evasion. The escape data were obtained from the Bloom lab (Greaney et al., 2022). For each residue (i), the P_e_(i) was calculated as:

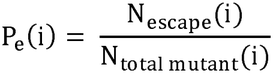

where N_escape_(i) is the number of mutations at position (i) that significantly reduce antibody binding, and N_total mutant_(i) is the total number of mutations tested. The normalised escape probability 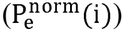 was then calculated using the min-max scaling, with no threshold applied to ensure all potential escape mutations were considered, given their evolutionary relevance.

#### B Cell Epitope Score

The B cell epitope scores (S_b_ ) were predicted using the BepiPred-3.0^57^. The score for each residue (i) reflects its probability of being part of a B cell epitope, with higher values indicating greater epitope potential. The normalisation was performed as:

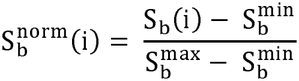

A threshold of 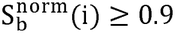 was set to retain residues critical for antibody recognition, minimising loss of immune function.

#### T Cell Epitope Score

T cell epitope scores (T_i_) were calculated using NetMHCpan 4.1 for MHC Class I and NetMHCIIpan 4.0 for MHC Class II to predict peptide binding affinities ^58,59^. MHC Class I analysis focused on 8-mer peptides, while MHC Class II analysis considered 18-mer peptides, reflecting an average peptide length for antigen presentation. The percentile rank of predicted binding affinity (%Rank_EL), where lower values indicate stronger binding, was converted to a peptide-level score S_j_ as:

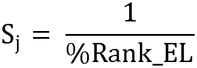

To distribute this score to individual residues, a position-specific weighting system was employed, acknowledging that not all residues contribute equally to MHC binding. The residue-level T cell epitope score (T_i_) for residue (i) was computed as:

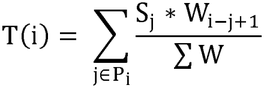

where P_i_ is the set of peptides covering residue (i), S_j_ is the peptide-level score, W_i−j+1_ is the positional weight for the residue’s position within the peptide (j) (with higher weights for anchor positions), and ∑*W* is the sum of all positional weights for that peptide. Positional weights were derived from MHC binding motifs specific to NetMHCpan and NetMHCIIpan outputs. Since both MHC Class I and Class II scores were calculated, we combined them to obtain a unified T-cell score using a weighted average:

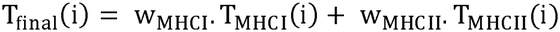

where T_final_(i) is the final T-cell score for residue i, T_MHCI_ (i) is the T-cell score from MHC Class I, T_MHCII_ (i) is the T-cell score from MHC Class II, and w_MHCI_ = w_MHCII_ = 0.5. Since Class I epitopes are essential for recognising infected cells, and Class II epitopes are crucial for generating antibody responses, providing equal weightage ensures balanced evaluation. The normalised scores (T^norm^(i)) were obtained by Min-Max scaling, with a threshold of T^norm^(i) ≥ 0.9 to preserve strong T cell epitopes.

#### Initial master sequence construction

The process started with the WT RBD sequence (Wuhan-Hu-1) as the starting point. An initial master sequence was generated using a hierarchical scoring framework that integrates mutational probability, escape probability, B-cell epitope score, and T-cell epitope score. A two-step scoring approach was employed to account for differential data availability. For positions 331-514, the weighted score was computed as:

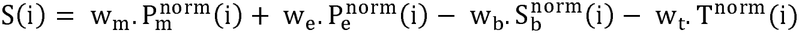

where 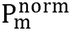 and 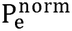 are the normalized mutation frequency and escape probability, and 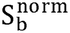 and T^norm^ are normalized epitope scores. Initial weights were set to w_m_ = 0.3, w_e_ = 0.5, w_b_ = 0.1 and w_t_ = 0.1, reflecting prioritisation of escape probability due to its role in immune evasion. These weights were subsequently optimised via a multi-objective genetic algorithm (NSGA-II). For positions 319-330, where escape probability data were unavailable, the scoring formula was adjusted to:

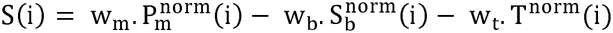

Initial weights were set to w_m_ = 0.4, w_b_ = 0.3, and w_t_ = 0.3, emphasising mutational probability and epitope retention in the absence of escape data. Weights were subsequently optimised via NSGA-II. A hierarchical rule was applied to ensure epitope preservation while enabling escape optimisation. First, residues with high B-cell epitope score 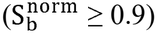 or high T-cell epitope score (T^norm^≥ 0.9) were designated as epitope-protected and retained regardless of weighted score, ensuring absolute preservation of predicted immunological sites. For all other residues, modification decisions were made based on the weighted score: residues with S(i) > 0 were flagged for modification (indicating high mutation frequency and/or escape probability with low epitope protection), while residues with S(i) ≤ 0 were retained. This two-stage approach prioritizes epitope preservation as a constraint while optimizing escape resistance for non-epitope positions.

#### Weight optimisation and refinement

To optimise the weights, a multi-objective genetic algorithm (NSGA-II) was implemented using the DEAP library ^60^. For residues after position 330, the algorithm maximised total escape (sum of 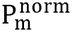 and 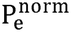 for modified residues) and minimised epitope loss (count of modified residues with 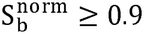 or 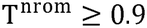). Each individual represented a weight set [w_m_,w_e_,w_b_, w_t_], initialised randomly in ([0, 1]), with a population of 100 evolved over 40 generations (μ = 100, λ = 200, crossover probability = 0.5, mutation probability = 0.3). Weights were normalised to sum to one within the evaluation function. The fitness function computed a score 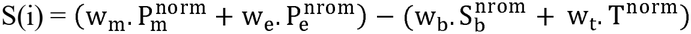, with modification if S(i)>0.

For residues before position 331, where escape probability data were unavailable, a separate NSGA-II optimisation was performed to optimise the weights w_m_,w_b_, w_t_. The algorithm maximised total mutation (sum of 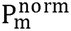 for modified residues) and minimised epitope loss (count of modified residues with 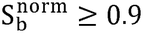 or T^nrom^ ≥ 0.9). Each individual represented a weight set [w_m_,w_b_,w_t_], initialized randomly in ([0, 1]), evolved over 40 generations with the same parameters (population = 100, μ = 100, λ = 200, crossover probability = 0.5, mutation probability = 0.3). Weights were normalised to sum to 1. The fitness function computed a score 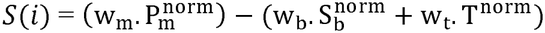, with modification if S(i)>0.

#### Master RBD (mRBD) sequence with characteristic mutations

Following the generation of the optimised master sequence, a secondary modification step was introduced to incorporate characteristic mutations observed in the variant dataset. Specifically, those mutations that have appeared in the VOCs and the variants considered for the study were termed characteristic mutations. At these positions, the consensus variant residue was substituted into the optimised master sequence, overriding the weighted-score decision if necessary. This refinement step ensures that the final antigen integrates both population-level consensus (via mutation-frequency-based NSGA-II selection) and known adaptive variants (via characteristic VOC mutations), balancing evolutionary adaptation with optimised escape resistance. The SARS-CoV-2 variants considered for the generation of the mutation-informed master RBD sequence (mRBD) are provided in **Table S4**.

#### Robustness analysis

Robustness of the weight optimisation was assessed through a sensitivity analysis, in which each weight was varied by ±5% to ±60% in 5% increments relative to the optimized value, while all other weights were held constant. For each variation, modification flags were recomputed using the scoring function S(i), and the overlap with the original flags was calculated as the fraction of residues with unchanged flags.

### Design of bioengineered *L. lactis* surface expressing mRBD and *in vitro* validation

The sequence of the WT RBD and the master RBD (mRBD) was codon-optimized and synthesized for optimum expression in *E. coli* and *L. lactis* by Gene2Protein and Twist Biosciences, USA, respectively. The sequence was then cloned into the GST vector for expression in *E. coli* using the primers mRBD_GST_FP: AGTGGATCCAGAGTTCAACCAAC and mRBD_GST_RP: GGCGGTCGAC TTAAAAATTAACACATTTATTTT and into the pNZ8048 vector backbone with a C-terminal M6 cell wall anchor (CWA_M6_) motif (424 bp) of *Streptococcus pyogenes* under nisin-inducible promoter (pNisA) to generate a surface-anchored recombinant *L*.*lactis* bacteria using the primers mRBD_pNisA_FP: GATGCATGCAGAGTTCAACCAAC and mRBD_pNisA_RP: GCTAGCGAAAAATTAACACATT TATTTTTAACT. The schematic of the construct designed for *L. lactis* is provided in **Fig. 6 Panel A: a-b**.

The final vector construct was sequence-verified prior to transformation into electrocompetent *L. lactis* NZ9000 cells by electroporation using a GenePulser system (Bio-Rad, USA), according to previously published protocols ^9,61^. Briefly, purified recombinant plasmids were added to electrocompetent *L. lactis* NZ9000 cells, which were then subjected to an optimized electrical pulse to facilitate plasmid uptake. Immediately following electroporation, the cells were recovered using GM17 medium and subsequently plated onto selective GM17 agar plates containing the required antibiotics for transformant selection. Positive recombinant colonies were propagated, and heterologous protein expression was induced using the optimized nisin concentration (15 ng/mL). Successful surface expression of the recombinant mRBD protein was subsequently confirmed through downstream molecular and immunological characterization assays.

### Assessment of cell surface expression of mRBD by Indirect Immunofluorescence Assay (IFA) and flow cytometry

To determine the surface expression of mRBD proteins on r*L. lactis*, an IFA was performed. Briefly, the cells were cultured overnight under the conditions mentioned in the previous sections. After incubation, the cells were pelleted at 5000 × g for 5 min, washed with 1x PBS, and subsequently fixed with 4% PFA on ice for 30 min. Then, the cells were washed 3 times with 1x PBS and blocked with 3% BSA in 1x PBS-T with 0.02% Tween 20, and incubated for 1 h at RT. After blocking, the cells were washed and probed with anti-RBD rabbit polyclonal antibody (1:25) for overnight at 4 °C. After giving three washes, the cells were then stained with FITC-conjugated goat anti-rabbit IgG (H + L) secondary antibody (1:500 dilution) (Thermo Fisher Scientific, USA) and mounted onto glass slide with Vectashield mounting media (Vector Laboratories, USA) for imaging purpose. Images were captured using the Leica confocal microscope with the FITC filter (excitation: 455-495 nm; emission: 505-555 nm).

To further determine the expression of RBD on the surface of *L. lactis*, flow cytometry analysis was performed ^62^. Briefly, 1×10^8^ r*L. lactis* cells were collected, fixed with 4% PFA, probed with rabbit-polyclonal primary antibody (1:25) for 1 h at RT, washed thrice with 1x PBST, and subsequently probed with anti-rabbit FITC-labelled secondary antibody (1:500). Finally, the cells were visualized in the BD LSR Fortessa flow cytometer (Excitation: 488 nm and Emission: 530 nm).

### *In vitro* functional evaluation of r*L*.*lactis* surface-displayed mRBD

To evaluate the functional activity of RBD expressed by recombinant *L. lactis*, particularly its ability to interact with its cognate receptor ACE2, a bacterial co-incubation assay was performed using HEK293T cells stably expressing ACE2 (HEK293T-ACE2) **(Fig. 7 Panel A)**. Briefly, approximately 8 × 10□ HEK293T-ACE2 cells were seeded in 12-well plates, with or without coverslips, and cultured until 80-90% confluency. WT-RBD- and mutant RBD (mRBD)-expressing *L. lactis* strains were grown in GM17 medium and induced with nisin (15 ng/mL) for 3 h.

Following induction, bacterial cultures at an MOI of ∼100 were harvested by centrifugation, washed once with sterile 1× PBS, and resuspended in DMEM supplemented with 10% FBS, without antibiotics. The bacterial suspensions were added to the HEK293T-ACE2 monolayers and co-incubated for 3 h at 37 °C in 5% CO_2_. Following incubation, the culture medium was removed, and the monolayers were gently washed with 1× PBS to remove non-adherent bacteria. To quantify total host cell-associated bacteria, including both surface-adherent and internalized populations, one set of monolayers was directly lysed with 1% Triton X-100. The lysates were serially diluted (∼1000-fold) and plated on GM17 agar, with or without chloramphenicol selection, for CFU enumeration. To selectively quantify internalized bacteria, a parallel set of monolayers was treated with 100 μg/mL ampicillin for 2 h at 37 °C in 5% CO_2_ in fresh DMEM containing 10% FBS. Following antibiotic treatment, the cells were washed with sterile PBS and lysed with 1% Triton X-100, and the released intracellular bacteria were quantified by CFU plating. The difference between total cell-associated and intracellular bacterial counts was used to estimate the relative contribution of bacterial adhesion and internalization.

To characterize the interaction of recombinant *L. lactis* with HEK293T-ACE2 cells, flow cytometry and confocal microscopy were performed. Following co-incubation, cells were fixed with 4% paraformaldehyde (PFA), blocked with 3% BSA in 1× PBS containing 0.05% Tween-20 (PBS-T), and permeabilized with 0.1% Triton X-100. Samples were subsequently incubated with a rabbit polyclonal anti-WT-RBD antibody, followed by a FITC-conjugated goat anti-rabbit secondary antibody. The stained samples were analyzed by flow cytometry or examined by confocal microscopy, as previously described ^9,44,62^.

### Assessing *in vivo* immunogenicity of mucosally administered r*L. lactis* in the murine model

Recombinant *L. lactis* surface-expressing the WT and mRBD proteins were induced with 15 ng/mL Nisin for 6 h prior to *in vivo* administration. The total culture volume, accounting for 1 × 10^9^ CFU/100 µL per mouse, was pelleted, washed with 1x PBS, and resuspended to a final volume of 1.5 mL. A similar procedure was followed for WT *L. lactis* cells.

### Experimental groups, immunization schedule, and sampling

#### Experimental groups

To assess the immunogenicity of oronasally administered r*L. lactis* expressing WT RBD and mRBD proteins, six-week-old 40 female BALB/c mice were maintained under a 12 h light/dark cycle with *ad libitum* access to pellet feed and autoclaved water. Before the experiment, the mice were randomly assigned to four groups (n = 10/group).

#### Immunization schedule

The control groups comprised Group A (PBS) and Group B (WT *L. lactis*), while the experimental groups included Group C (WT RBD-r*L. lactis*) and Group D (mRBD-r*L. lactis*). Each group was housed separately under identical conditions to prevent intergroup contamination. Group A received PBS (100 μL orally and 50 μL intranasally), whereas Groups B, C, and D received 1 × 10□ CFU of the respective *L. lactis* formulations (100 μL orally and 50 μL intranasally). The immunization schedule is presented in (**Fig. 8 Panel A)**.

#### Sampling

On day 16, fresh fecal samples were collected from all mice for bacterial plating and retrieval analysis as per published methods ^28^. At day 28, all mice were euthanized, and blood, spleen, trachea, lungs, small intestine, and caecum were collected for serum and lavage preparation, RNA extraction, and flow cytometric analysis.

For lavage collection, the trachea, small intestine, and caecum were placed in sterile petri dishes, rinsed with 1× PBS, and carefully opened using sterile forceps and scissors. Subsequently, 500 μL of 1× PBS was added to each tissue sample, and the luminal contents were gently scraped to collect the lavage fluid, as previously described ^29^. For the caecal tissue, excess fecal content was carefully removed from the opened tissue, followed by a brief wash with 1× PBS prior to processing for lavage sample collection.

For RNA isolation, spleen, lung, and a portion of small intestinal tissue were collected from five mice per group (n=5) and placed in sterile Petri dishes containing 400 μL of TRIzol reagent. The tissues were finely minced using a sterile surgical blade and subsequently processed according to standard downstream protocols for RT-qPCR analysis to quantify the transcript-level expression of various cytokines. Details of the cytokine-specific primers used in the study are provided in **Table S3**. In parallel, spleen and lung tissues obtained from the remaining five mice per group were processed separately for flow cytometric analysis, as described later.

### Retrieval of viable *L. lactis* from fecal pellets of immunized mice

To evaluate the survivability of *L. lactis* during transit through the mucosal tract, including the harsh gastrointestinal environment, fecal samples were collected on day 16 post-immunization. The samples were serially diluted, and aliquots from the 10^-3^ dilution were plated onto GM17 agar supplemented with chloramphenicol (20 μg/mL). The plates were incubated overnight at 30°C under static conditions. Colony formation was assessed the following day, and colony-forming units (CFU) were enumerated and calculated according to a previously published protocol ^63^. To verify the sequence of the recovered bacteria, WT/mRBD gene-specific colony PCR was performed with representative colonies from each plate. Randomly selected colonies from each plate were picked and analyzed for plasmid stability using gene-specific primers, confirming the expected sequences of the recovered isolates.

### Assessing secretory IgA (sIgA) in lavages and serum IgG in blood by Indirect ELISA

To evaluate RBD-specific mucosal secretory IgA (sIgA) and systemic IgG responses in immunized mice, indirect ELISA was performed using tracheal, small intestinal, and caecal lavage samples for sIgA detection, and serum samples for IgG estimation. Lavage samples were analyzed starting at a 1:10 dilution, whereas serum samples were tested starting at a 1:2 dilution. Briefly, 250 ng per well of purified recombinant RBD protein (WT RBD or mRBD, coated separately) was immobilized onto 96-well ELISA plates using 1× coating buffer (sodium bicarbonate buffer, pH 7.5) by overnight incubation at 4 °C. The following day, plates were washed twice with 1× PBS and once with 1× PBS-Tween (PBS-T). Respective samples were then added to the wells, followed by serial two-fold dilutions. Plates were incubated at room temperature for 2 h and subsequently washed as described above. Thereafter, HRP-conjugated anti-mouse secondary antibody diluted 1:3500 was added to each well and incubated for an additional 2 h at RT. After washing, the plates were developed with 1x TMB substrate (Sigma), and the reaction was terminated with H□SO□ stop solution. Finally, the absorbance was measured at 450 nm using an Epoch 2 microplate reader (BioTek, USA). The OD□□□ values were plotted using GraphPad Prism software to determine endpoint antibody titers.

### Immunophenotyping of T cell subsets by flow cytometry

To evaluate the cellular immune responses induced by r*L. lactis*, immunophenotyping of major T cell subsets was performed using multicolor flow cytometry on cells isolated from the spleens and lungs of immunized mice. Briefly, tissues were washed with 1× PBS, finely minced in RPMI medium, and passed through a 70 μm cell strainer to obtain single-cell suspensions. The cell suspensions were then layered over Histopaque-1077 (Sigma) and centrifuged to isolate the buffy coat layer containing splenocytes and lung lymphocytes, respectively. The isolated cells were counted using a hemocytometer, and approximately 2 × 10□ cells were used for subsequent staining procedures. Cells were incubated with 0.5 μL each of fluorochrome-conjugated anti-mouse FITC-CD3^+^, APC-Cy7-CD4^+^, and PE-CD8^+^ antibodies on ice for 15 min. Following incubation, the cells were washed with 1× PBS and stained with 0.5 μL of 7-AAD viability dye for an additional 15 min. The cells were then washed again with 1× PBS, resuspended in 0.5% BSA solution, and acquired using a BD LSRFortessa flow cytometer (USA) with the gating strategy shown in **Fig. S8-9**.

### Histopathological analysis of lung and intestine tissue

To check the effect of mucosal administration of r*L. lactis* on lungs or intestinal tissue, approximately 0.10 gm of the tissue was collected from euthanised mice on day 28 and fixed in 10 % neutral buffered formalin (NBF), processed, and sectioned (∼5 µm thick slices) following standard published protocols ^44,64^. The paraffin-embedded tissue sections were deparaffinized, rehydrated, and stained with hematoxylin and eosin (H&E). Histopathological evaluation and blind scoring were performed by light microscopy to assess inflammatory cell infiltration, alveolar integrity, and epithelial damage.

### *In vitro* neutralization of Spike_LV_ particles by immunized sera or gastric lavages (PVNA)

The *in vitro* PVNA was performed to evaluate the functional neutralizing capacity of anti-RBD antibodies against SARS-CoV-2 Spike-pseudotyped lentiviral particles **(Fig. 11 Panel A)**. Briefly, HEK293T cells stably expressing human ACE2 were seeded into 96-well tissue culture plates at a density sufficient to achieve approximately 70-80% confluency at the time of infection. Cells were maintained in complete DMEM supplemented with 10% FBS and incubated overnight at 37 °C with 5% CO_2_. On the day of the experiment, the culture medium was replaced with fresh serum-containing medium prior to infection. For neutralization, Spike_LV_ at 100 TCID_50_ was pre-incubated with serial dilutions of anti-RBD antibodies, immunized sera, or gastric lavage samples at 37 °C for 1 h to allow formation of antibody-virus complexes. Virus-only and cell-only controls were included in all experiments. Following the neutralization step, the antibody-virus mixtures were added to HEK293T-ACE2 monolayers and incubated under standard culture conditions to permit viral entry. After the appropriate post-infection incubation period, viral neutralization was assessed using multiple complementary readouts. Cell viability was quantified using the standard MTT assay, wherein mitochondrial metabolic activity served as an indirect indicator of protection against virus-induced CPEs. In parallel, CPEs were monitored microscopically to assess virus-mediated cellular damage. To directly quantify viral entry, intracellular viral gene expression was measured by qRT-PCR targeting lentiviral reporter transcripts and normalized to host housekeeping genes. Details of the primers used for RBD gene analysis are provided in **Table S3**. Additionally, intracellular accumulation of Spike_LV_ particles was visualized by confocal microscopy after immunostaining, thereby confirming spatially reduced viral entry in the presence of neutralizing antibodies. The neutralization efficacy was expressed as percentage protection relative to virus-only controls.

### *In vitro* neutralization of SARS-CoV-2 Wuhan-Hu-1 virus and Isolate hCoV-19/USA/New York/PV96109/2023 (Lineage JN.1; Omicron Variant)

To validate the biological relevance of the antibody responses beyond pseudovirus systems, a neutralization assay using the SARS-CoV-2 Wuhan-Hu-1 and isolate hCoV-19/USA/New York/PV96109/2023 (Lineage JN.1; Omicron Variant) virus was performed under biosafety level 3 (BSL-3) containment at the BRIC-National Institute of Biomedical Genomics (BRIC-NIBMG), Kalyani, in accordance with institutional biosafety guidelines and regulatory approvals. All experimental procedures involving infectious SARS-CoV-2 were carried out by trained personnel using appropriate personal protective equipment, including powered air-purifying respirators, impermeable gowns, and double gloves. All work was conducted within certified Class II biosafety cabinets, and all materials were decontaminated using approved chemical disinfectants or autoclaving before disposal. For the neutralization assay, SARS-CoV-2 Wuhan-Hu-1 virus and isolate hCoV-19/USA/New York/PV96109/2023 at a multiplicity of infection (MOI) of 0.1 were incubated with serial dilutions of serum (1:50) or mucosal (1:5) antibody samples at 37 °C for 1 h to allow antibody-virus interactions. Following incubation, the virus-antibody mixtures were added to VeroE6 TMPRSS2 T2A ACE2 cell monolayers maintained under appropriate culture conditions. Virus-only controls and uninfected cell controls were included in parallel.

After infection, the cells were incubated for a defined period to permit viral replication. Neutralisation efficacy was assessed by quantifying viral RNA levels in cell lysates using RT-qPCR targeting conserved viral genes, including RdRp. Reduced viral genome copy numbers were interpreted as evidence of effective neutralisation. Relative viral RNA expression levels were quantified and expressed as fold change relative to GAPDH-normalised PBS-treated controls. Primer sequences for GAPDH and RdRp genes are provided in **Table S3**. All post-infection samples were chemically inactivated before removal from the BSL-3 facility for downstream analyses.

### Statistical analysis

All microscopy images were processed using ImageJ. The data obtained from the ELISA, viability assays, nuterilization, etc., were analyzed using one-way ANOVA in GraphPad Prism 6.0 software and cytokine gene expression analysis was performed using the Mann-Whitney test in GraphPad Prism 8.0 software. P-values less than or equal to 0.05 (*P* ≤ 0.05) were considered statistically significant.

## Results

### Variant and WT RBD proteins were expressed and purified

Following sequence confirmation, the recombinant RBD proteins corresponding to the WT SARS-CoV-2 strain and five variant lineages, Alpha (α; B.1.1.7), Beta (β; B.1.351), Gamma (γ; P.1), Delta (δ; B.1.617.2), and Delta-plus (δ+; B.1.617.2.1), were successfully expressed in *E. coli* Rosetta 2 DE3 cells and purified. Each variant incorporated lineage-defining amino-acid substitutions within the RBD, including N501Y (α), K417N/E484K/N501Y (β), K417T/E484K/N501Y (γ), L452R/T478K (δ), and K417N/L452R/T478K (δ+). The SDS-PAGE analysis of the purified rRBD proteins revealed a dominant band migrating at the expected molecular weight (∼52 kDa), confirming the purity and integrity of the expressed protein **(Fig. 1 Panel B: a-f)**.

### Immunoreactivity and cross-reactivity of variant-specific anti-RBD polyclonal antibodies

To confirm the immunoreactivity of the GST-tagged recombinant RBD proteins and the successful generation of variant-specific antibodies, purified WT and variant RBD proteins were analysed by Western blot using the corresponding rabbit hyperimmune sera. A distinct immunoreactive band was detected at the expected molecular weight (∼52 kDa) for each recombinant RBD protein **(Fig. 1 Panel B: h-m)**, confirming successful expression of the recombinant antigens and the production of antigen-specific polyclonal antibodies.

The cross-reactivity of the variant-specific hyperimmune sera was subsequently evaluated by indirect ELISA using recombinant WT RBD as the capture antigen. Hyperimmune sera raised against the α, β, γ, δ, and δ+ RBD variants, as well as the anti-RBD polyclonal antibody cocktail, all exhibited detectable binding to the WT RBD, although with varying levels of reactivity **(Fig. 1 Panel B: n-o)**. The antibody cocktail showed the highest overall binding, whereas individual variant-specific sera displayed differential recognition of the WT antigen. These findings demonstrate that antibodies elicited against distinct SARS-CoV-2 RBD variants retain cross-reactive recognition of the ancestral WT RBD, indicating the preservation of shared antigenic determinants despite sequence variation among the RBD variants.

### Pseudotyped SARS-CoV-2 Spike_LV_ particles assembly and release were confirmed

The Spike_LV_ particles expressing the spike glycoprotein of SARS-CoV-2 Wuhan-Hu-1 were successfully generated in HEK293T cells following transient co-transfection with the lentiviral backbone, spike expression construct, and helper plasmids. Images captured by an epifluorescence microscope (Olympus 1X) showed strong ZsGreen expression in transfected HEK293T-ACE2 cells within 48-96 h post-transfection, confirming efficient packaging of the reporter cassette into lentiviral particles, efficient lentiviral assembly, and release **(Fig. S1)**.

Sequential harvesting of culture supernatants at 24 h intervals over 72-84 h yielded reproducible viral preparations with consistent infectivity profiles. Clarification and filtration of harvested supernatants resulted in visibly debris-free preparations suitable for downstream infectivity and biophysical analyses.

### Spike_LV_ particles exhibited typical morphological and biophysical attributes

FE-SEM analysis revealed spherical to quasi-spherical viral particles with diameters consistent with lentiviral morphology. Individual particles displayed a relatively uniform size distribution, with smooth surface contours indicative of intact envelope structure **(Fig. 2 Panel B: a)**. Similarly, TEM visualization further confirmed the presence of enveloped particles with electron-dense cores, characteristic of lentiviral architecture. The observed particle diameters ranged approximately from 100 to 200 nm, consistent with pseudotyped lentiviral particles bearing surface spike glycoproteins **(Fig. 2 Panel B: b)**.

Additionally, DLS analysis demonstrated a unimodal size distribution with a mean hydrodynamic diameter of approximately 150-170 nm, consistent with the expected size range of Spike_LV_ **(Fig. 2 Panel B: c)**. Zeta potential measurements showed a net negative surface charge (approximately -21 mV), suggesting colloidal stability of the viral suspension and minimal aggregation under storage conditions **(Fig. 2 Panel B: d)**. This surface charge profile is consistent with enveloped viral particles and supports their suitability for reproducible *in vitro* assays.

In addition, NTA data corroborated the particle size distribution and revealed a particle concentration of approximately 10□ particles/mL, confirming adequate yield for downstream assays. The D10, D50, and D90 values indicated that the majority of particles fell within a narrow size range, supporting consistent preparation **(Fig. S2)**.

### Quantification of viral (Spike_LV_) infectivity titre

The infective titre of the harvested Spike_LV_ particles was quantified using the TCID_50_ assay. Viral titres increased progressively with successive harvests, reaching peak infectivity between 48 h and 72 h post-transfection. The calculated TCID_50_ values indicated reproducible viral yields across independent preparations, demonstrating consistency in the production protocol **(Fig. 2 Panel B: e)**.

These results established a defined working dilution range for downstream *in vitro* neutralization experiments, ensuring that antibody-mediated inhibition could be assessed under controlled and reproducible infection conditions.

### Establishment of an *in vitro* ACE2-dependent infection model using Spike_LV_ particles

To validate functional spike-mediated entry, Spike_LV_ particles were used to transduce HEK293T-ACE2 cells. A robust intracellular reporter signal was observed in ACE2-expressing cells following exposure to Spike_LV_ **(Fig. 2 Panel B: h-i)**, whereas a negligible signal was detected in control HEK293T cells lacking ACE2 expression **(Fig. 2 Panel B: f-g)**. Confocal microscopy demonstrated the intracellular accumulation of Spike_LV_-associated fluorescence, confirming productive entry rather than surface attachment alone. These findings established a reliable, ACE2-dependent *in vitro* infection model for quantitatively assessing antibody-mediated neutralisation.

### Variant-specific anti-RBD antibodies effectively neutralize Spike_LV_ particles

Neutralization of Spike_LV_ was next assessed using a standard PVNA assay. Individual variant-specific anti-RBD antibodies conferred partial, dose-dependent protection of HEK293T-ACE2 cells, as measured by MTT-based cell viability assays. At 1:1000 antibody dilution, neutralization efficacy declined markedly for all individual antibodies, indicating limited potency when targeting single antigenic specificities under stringent conditions. In contrast, the antibody cocktail (anti-RBD-pAb-C) consistently exhibited superior neutralizing efficacy, resulting in significantly higher cell viability than individual antibodies **(Fig. 3 Panel A: b)**. These results indicate that combining multiple variant-specific antibody specificities enhances functional neutralization against WT Spike_LV_.

### Antibody-dependent Spike_LV_ neutralization resulted in reduced viral accumulation

The CPEs were first evaluated using Nikon TS100 inverted light microscopy at 20x magnification to assess the overall impact of antibody-mediated neutralization on Spike_LV_-induced cellular damage. Cells exposed to Spike_LV_ alone (virus control) exhibited pronounced CPEs, characterized by cell rounding, detachment, and disruption of monolayer integrity, indicating efficient viral entry and replication **(Fig. 3 Panel B: c)**. In contrast, treatment with individual anti-RBD antibodies resulted in a partial reduction of CPEs, with antibodies raised against WT and αRBD **(Fig. 3 Panel B: e, g)** conferring greater preservation of cell morphology compared to antibodies targeting β, γ, δ and δ+ RBDs **(Fig. 3 Panel B: i, k, m, o)**. These observations suggest differential neutralizing capacities among variant-specific antibodies at the cellular level.

To specifically visualise intracellular Spike_LV_ following antibody-mediated neutralisation, infected HEK293T-ACE2 cells were examined by confocal microscopy (Leica TCS confocal microscope (63× objective). Virus control samples exhibited prominent intracellular Spike_LV_-associated fluorescence **(Fig. 3 Panel B: d)**, confirming successful viral entry into host cells. In contrast, treatment with variant-specific anti-RBD antibodies resulted in an overall reduction in intracellular Spike_LV_ fluorescence relative to the virus control, although the extent of the signal reduction varied among antibody groups **(Fig. 3 Panel B: f, h, j, l, n, p)**. These qualitative observations were consistent with the reductions in viral transcript levels and improved cell viability observed in the corresponding RT-qPCR and cell viability assays.

However, neutralisation with anti-RBD cocktail resulted in a near-complete abrogation of intracellular Spike_LV_ signal **(Fig. 3 Panel B: q, r)**, with fluorescence levels approaching those observed in uninfected cell controls **(Fig. 3 Panel B: a, b)**. This enhanced neutralisation was accompanied by marked preservation of cellular morphology and minimal CPEs. These results indicate that while individual variant-specific antibodies retain partial neutralising activity, the combined anti-RBD cocktail provides superior functional neutralisation by simultaneously limiting viral entry, intracellular accumulation, and virus-induced cytopathology.

### Quantitative assessment of viral titer following antibody neutralisation

Quantification of Spike_LV_ genome equivalents by RT-qPCR revealed a substantial decrease in viral transcripts following neutralisation with the anti-RBD antibody cocktail. For absolute quantification of viral transcripts, a standard curve corresponding to the SARS-CoV-2 Spike RBD gene was generated using a pcDNA 3.1 (-) RBD plasmid **(Fig. S3)**. While individual antibodies reduced viral titers to varying degrees, the anti-RBD antibody cocktail achieved the greatest reduction, resulting in near-baseline transcript levels comparable to those of uninfected controls **(Fig. 3 Panel B: s)**.

These results demonstrate that combining antibodies in the form of an antibody cocktail, each targeting distinct RBD variants, significantly enhances functional neutralisation of Spike_LV_, limits the intracellular accumulation of viral particles, and reduces the viral copy number compared to individual RBD variant-specific antibodies.

### Computational derivation of a mutation-informed master RBD (mRBD) using the EPIC-T framework

The generation of an mRBD sequence was achieved using an EPIC-T framework, a multi-objective computational strategy that explicitly integrates evolutionary pressure, immune escape propensity, and immune epitope conservation into antigen design. This framework treats antigen engineering as a constraint-guided optimisation problem, rather than a consensus-based averaging exercise.

#### Landscape of mutational dynamics and immune constraints across the RBD

Initial parameter calculations across the RBD region (residues 319-541) revealed distinct and non-uniform spatial distributions of evolutionary and immunological features. Normalised mutational probability (P□n□□□) exhibited pronounced peaks at residues previously implicated in variant emergence, with a threshold of P□n□□□ ≥ 0.2 identifying 20 residues as evolutionarily labile and eligible for modification **(Fig. 4 Panel A: a)**. These positions largely coincided with known variant-defining substitutions, confirming that the computational pipeline faithfully captured biologically relevant evolutionary signals. Escape probability (P□n□□□), calculated for residues 331-541 using experimentally derived escape maps, displayed elevated values at immunodominant and antibody-sensitive sites, highlighting regions under strong immune selection **(Fig. 4 Panel A: b)**.

**Figure 4.**
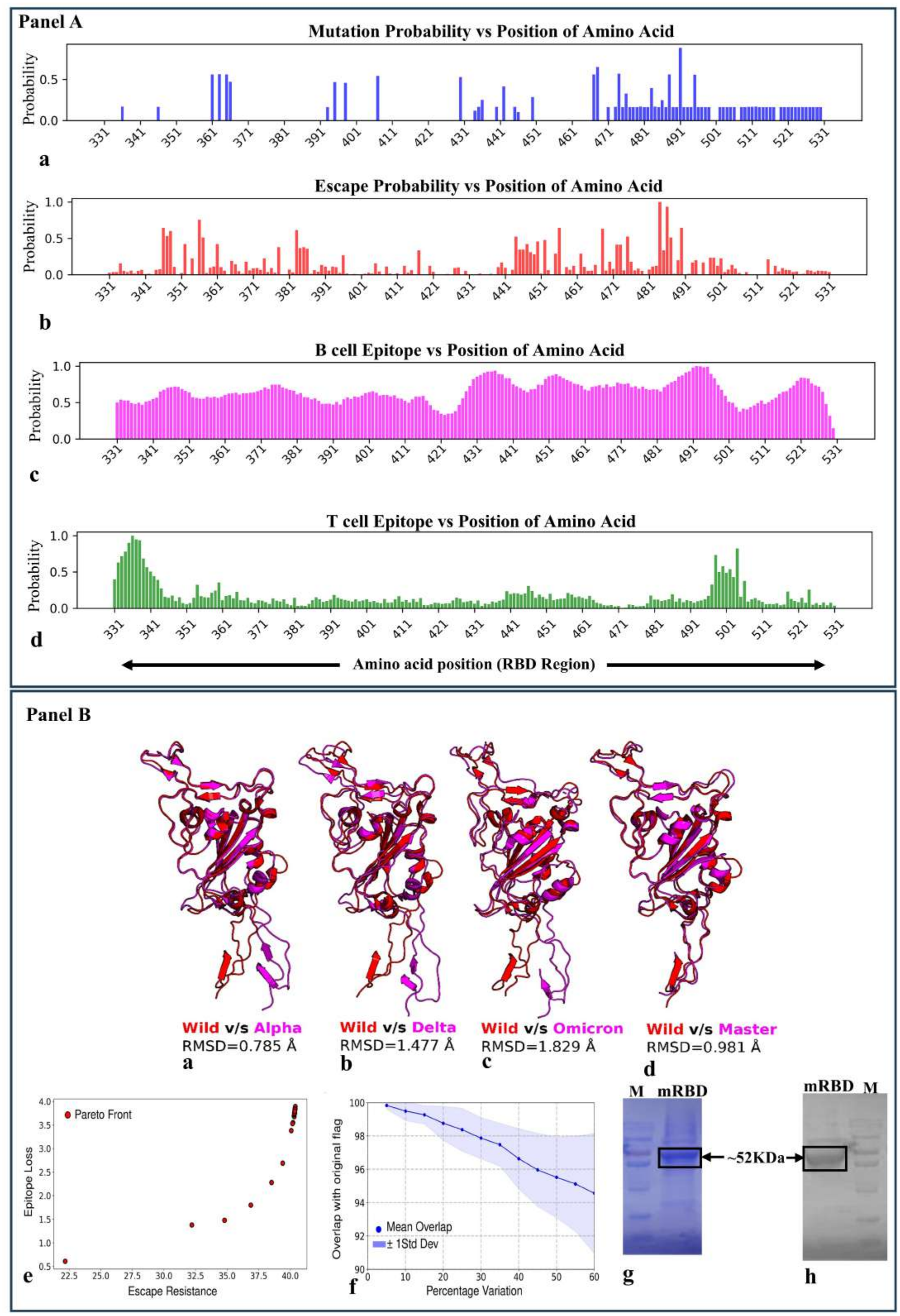
**Panel A: Computational framework for mutation-informed mRBD design and validation using the EPIC-T framework.** Residue-wise distribution of evolutionary and immunological parameters across the SARS-CoV-2 WT RBD (residues 319-541). Mutation probability **(a, blue)** and escape probability **(b, red)** highlight evolutionarily labile and immune-evasive positions, respectively. B-cell epitope scores **(c, magenta)** identify residues with high antibody recognition potential, while T-cell epitope scores **(d, green)** indicate positions contributing to MHC-mediated antigen presentation. Together, these profiles define the constraint landscape used for sequence optimization. **Panel B: Structural comparison of WT RBD with other mutants and master RBD**. Superimposition of the two structures demonstrates high structural conservation, with a root-mean-square deviation (RMSD) less than 1.5 Å, indicating preservation of the overall fold despite the incorporation of evolution-informed mutations in alpha **(a)**, delta **(b)**, Omicron **(c)**, and Master **(d)**. Pareto front illustrating the trade-off between escape resistance and epitope loss during sequence optimization. Each point represents a candidate solution, highlighting the balance between maximizing evolutionary coverage and preserving immune recognition **(e)**. Robustness analysis of EPIC-T-derived sequence optimization. The sensitivity of residue modification decisions was assessed as parameter weights varied. Mean overlap with the original modification profile remains high (>94%) across perturbations, with shaded regions representing ±1 standard deviation, indicating stability and reliability of the optimization framework **(f)**. SDS-PAGE image of the purified mRBD protein showed a clear, distinct band corresponding to the expected molecular weight (∼52 kDa) **(g)**. Western blot analysis confirmed expression and immunoreactivity with the anti-mRBD antibody. A distinct band corresponding to the expected molecular weight (∼52 kDa) is observed, validating successful expression and immunoreactivity **(h)**.

In contrast, B-cell epitope scores (S□n□□□), predicted using BepiPred-3.0, identified 11 residues with high epitope potential (≥0.9) that were preferentially conserved to maintain antibody recognition **(Fig. 4 Panel A: c)**. To validate the T-cell epitope prediction strategy, representative heatmaps depicting the highest-affinity peptide-HLA interactions across selected MHC Class I and Class II alleles demonstrated broad T-cell epitope coverage within the SARS-CoV-2 RBD **(Fig. S4)**. Residue-wise distributions of the individual MHC Class I and MHC Class II scores, together with the integrated T-cell epitope score, illustrated the positional contribution of each MHC class to the final residue-level T-cell score used in the EPIC-T optimisation framework **(Fig. S5)**. In addition, the residue-level T-cell epitope scores, derived from NetMHCpan (Class I) and NetMHCIIpan (Class II) predictions and integrated through positional weighting, revealed four residues with strong pan-HLA binding potential (Tn□□□ ≥ 0.9). The unified T-cell score demonstrated a smooth positional distribution, with prominent peaks corresponding to known anchor residues critical for antigen presentation **(Fig. 4 Panel A: d)**.

These analyses, thus, demonstrate that evolutionary volatility, immune escape potential, and immune recognition are spatially decoupled yet overlapping forces, underscoring the necessity for a multi-constraint optimisation strategy such as the EPIC-T framework.

#### Incorporation of variant-defining mutations and final master sequence assembly

Following optimisation, the initial master sequence was refined by explicitly incorporating characteristic mutations observed across VOCs and emerging lineages included in the dataset (Alpha, Beta, Gamma, Delta, Omicron, BA.1, BA.2, BA.4, BA.5, BQ.1.1, XEC, KP.2.3, KP.3.1.1, and JN.1).

These substitutions were retained or reintroduced, overriding optimisation-driven exclusions where necessary, to ensure that the final construct reflects real-world evolutionary trajectories while maintaining immune recognisability. This refinement step is central to the EPIC-T strategy, wherein antigen design is constrained not only by theoretical optimisation but also by empirical evolutionary relevance.

#### Computational optimization and structural validation of the mutation-informed mRBD

Structural integrity of the master sequence was assessed through comparative structural overlays using Mol* (Molstar). To capture the major structural transitions during SARS-CoV-2 evolution, representative variants were selected to reflect the major evolutionary transitions of SARS-CoV-2, including Alpha (the earliest VOC), Delta (the terminal pre-Omicron VOC), and Omicron (the first highly divergent VOC). Overlay of the mRBD with the Wuhan-Hu-1 reference structure yielded an RMSD of 0.981 Å, indicating high structural conservation. In contrast, Alpha, Delta, and Omicron RBDs exhibited RMSDs of 0.785 Å, 1.477 Å, and 1.829 Å, respectively, relative to the WT, reflecting substantial conformational divergence **(Fig. 4 Panel B: a-c)**.

Direct pairwise comparison of the master sequence with Alpha, Delta, and Omicron revealed RMSDs of 0.761 Å, 1.488 Å, and 1.932 Å, respectively, confirming that the mRBD occupies a structural intermediate space aligned with multiple evolutionary endpoint**s** rather than any single variant **(Fig. S6)**.

To reconcile the competing objectives of maximising evolutionary coverage while minimising immune epitope loss, weight optimisation was performed using NSGA-II. For residues spanning positions 331-541, the algorithm optimised the trade-off between total escape resistance (combined P□n□□□ and P□n□□□) and epitope preservation (B- and T-cell scores), yielding a Pareto front that explicitly visualised this balance **(Fig. 4 Panel B: e)**.

From this Pareto front, an optimised weight set (w□ = 0.41, w□ = 0.59, w□ = 0.001, w□ = 0.001) was selected, reflecting the prioritisation of immune-escape resistance under evolutionary pressure while imposing minimal epitope disruption. The convergence of *w*_*b*_ and *w*_*t*_ to near-zero values indicates that hard epitope-prediction thresholds are sufficient to preserve predicted epitope sites. This finding validates the two-stage decision framework wherein hard thresholds enforce epitope preservation while weighted scores optimise escape resistance for non-epitope residues. This solution demonstrated 94.6% overlap with threshold-based residue-modification flags, indicating strong concordance between the heuristic and optimisation-driven approaches. This high overlap demonstrates that NSGA-II optimisation and simple threshold-based filtering yield largely equivalent results, suggesting that the underlying data landscape is highly structured, and the decision landscape is not sensitive to optimisation-specific artifacts.

Robustness analysis further validated the stability of EPIC-T-based decisions. Sensitivity testing across ± 5 % to ± 60 % weight perturbations revealed a mean overlap of 0.979 ± 0.012 at ± 30 % variation **(Fig. 4 Panel B: f)**, indicating minimal changes to modification decisions. Even at ±60% weight variation, overlap remained above 94%. These results demonstrate that EPIC-T modification decisions are resilient to parameter uncertainty, a critical requirement for translational antigen design.

#### Structural fidelity and ACE2-binding compatibility of the mRBD

*In silico* docking analysis was performed to evaluate whether evolutionary integration through the EPIC-T framework altered receptor engagement of the designed mRBD. Docking of both WT RBD and mRBD to human ACE2 using HADDOCK revealed the WT RBD exhibiting a HADDOCK score of -118.2 ± 9.4 and the mRBD showing a score of -105.8 ± 8. The 12.4-point difference in docking score reflects differences in the sampled conformational space and scoring-function bias rather than absolute binding affinity.

The electrostatic interactions remained strongly favourable for both constructs, with the mRBD demonstrating enhanced electrostatic contribution (-281.4 ± 47.4) relative to the WT RBD (-189.6 ± 9.7), suggesting preserved charge complementarity at the ACE2 interface. Van der Waals and desolvation energy components were also within comparable ranges, and buried surface area values remained similar between WT RBD (1888.3 ± 156.9 Å^2^) and mRBD (1739.9 ± 143.4 Å^2^) **(Fig. S7)**. Taken together, these parameters indicate that EPIC-T-mediated evolutionary integration preserves structural and energetic features essential for ACE2 engagement, thereby maintaining antigenic authenticity of the designed construct.

These results thus establish EPIC-T as a next-generation antigen design paradigm that differs fundamentally from traditional consensus-based approaches. By simultaneously accounting for mutation frequency, immune escape landscapes, B-cell and T-cell epitope preservation, and evolutionary robustness, EPIC-T enables the rational construction of antigens that are evolution-aware, immunologically constrained, and structurally stable, designed to elicit broadly reactive immune responses while remaining resilient to ongoing viral diversification.

### Recombinant mRBD protein was purified from *E. coli*, and anti-mRBD antibodies were generated in rabbits

The EPIT-T-based mRBD sequence was cloned into *E. coli*, and the recombinant mRBD protein was successfully expressed and purified using column chromatography, yielding a dominant band at ∼52 kDa, consistent with its expected molecular weight **(Fig. 4 Panel B: g)**. Polyclonal antibodies isolated from hyperimmune rabbit sera were evaluated for immunoreactivity. Western blot analysis confirmed specific recognition of the mRBD protein, as evidenced by detection of an immunoreactive band at ∼52 kDa **(Fig. 4 Panel B: h)**.

### Anti-mRBD antibodies neutralize WT Spike_**LV**_ **and inhibit viral entry**

The functional validation of anti-mRBD antibodies was performed using an *in vitro* neutralisation assay with pseudotyped Spike_LV_ in HEK293T-ACE2 cells. Anti-mRBD antibodies demonstrated a clear dose-dependent neutralizing activity, as evidenced by increased cellular protection **(Fig. 5 Panel A: b)**. Maximum protection was observed at higher antibody concentrations (1:100), with a progressive reduction in cell protection upon serial dilution of the antibodies, consistent with antibody-mediated neutralization kinetics.

**Figure 5.**
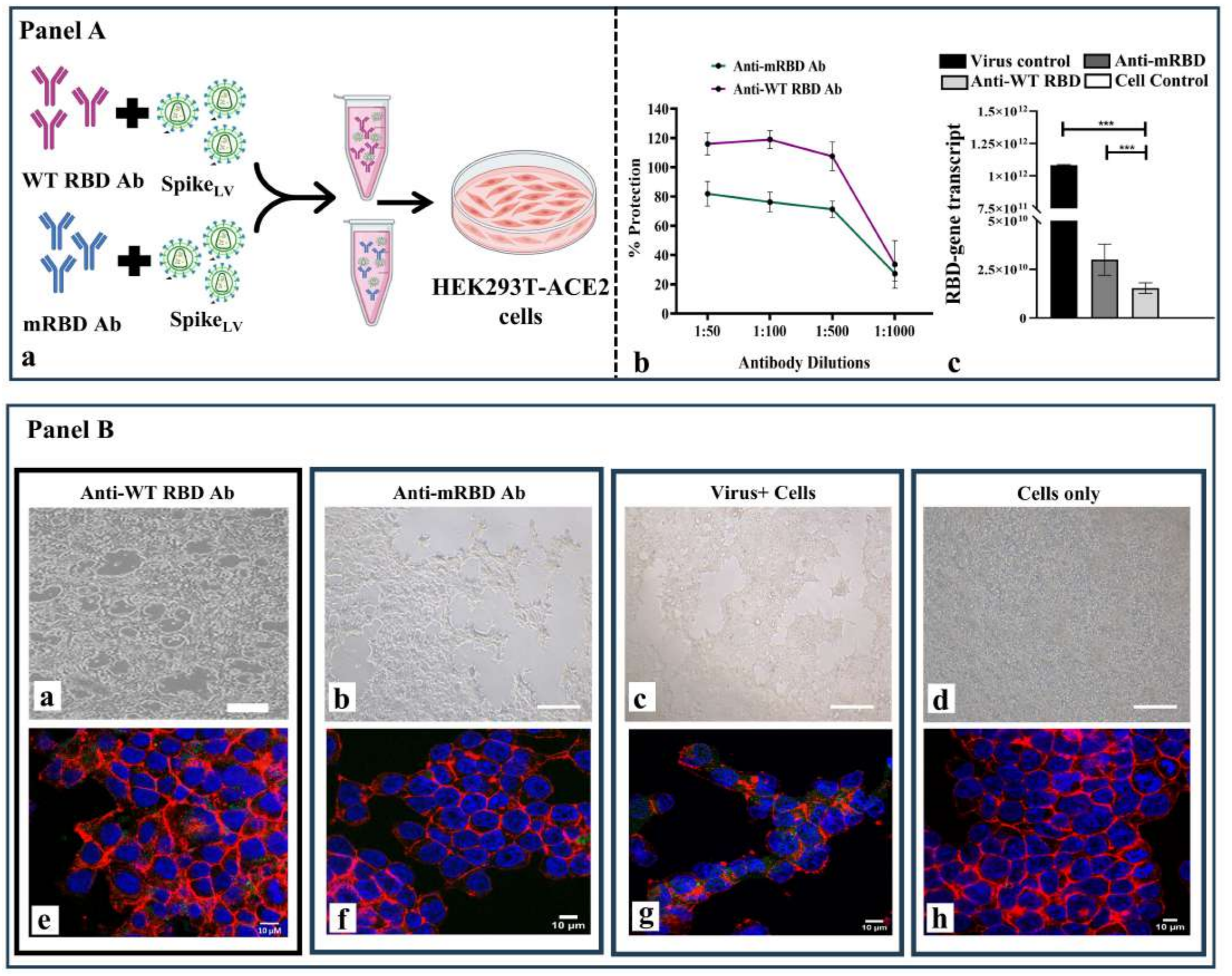
**Panel A: Functional validation of anti-mRBD antibody and Spike_LV_ neutralization capacity.** Schematic showing the comparative efficacy of *in vitro* neutralization between anti-WT RBD and mRBD antibodies in HEK293T-ACE2 cells **(a)**. HEK293T-ACE2 cells infected with Spike_LV_ particles (100 TCID_50_) pre-treated with serially diluted anti-RBD/mRBD antibodies (1:50 to 1:1000 dilution) showed significantly higher protection of HEK293T-ACE2 cells **(b)**, with a reduction in RBD gene copy number when neutralized with anti-mRBD antibodies compared to WT-RBDs**(c)**. Statistical significance is indicated (*p ≤ 0.05, **p ≤ 0.01, ***p ≤ 0.001; ns, not significant). **Panel B: Reduction in progressive accumulation of Spike**_**LV**_ particles pre-treated with anti-WT/mRBD antibodies. Brightfield images **(a**,**b)** demonstrated reduced CPEs in HEK293T-ACE2 cells, whereas confocal images **(e**,**f)** revealed decreased fluorescence intensity, indicating a lower intracellular viral load after Anti-WT/mRBD antibody treatment and preservation of cell morphology. The virus-only control exhibited pronounced CPEs **(c)** and a strong intracellular viral fluorescence signal **(g)**, whereas the uninfected control (cells only) maintained intact cell morphology with no detectable background fluorescence **(d**,**h)**. Scale bars: 10 µM.

Quantitative RT-PCR analysis was performed to assess intracellular viral burden following antibody-mediated neutralisation. Treatment with anti-mRBD polyclonal antibodies resulted in a substantial reduction in intracellular RBD transcript levels compared to virus control samples, indicating effective inhibition of viral entry and/or early replication events **(Fig. 5 Panel A: c)**. This reduction was most pronounced at lower antibody dilutions, while a gradual increase in detectable RBD transcripts was observed at higher dilutions, reflecting a dilution-dependent loss of neutralisation efficacy.

Following neutralisation of Spike_LV_ with anti-WT RBD or anti-mRBD antibodies, light microscopy showed preservation of cellular morphology and reduced Spike_LV_-induced morphological changes relative to the virus control **(Fig. 5 Panel B: a-d)**. Confocal microscopy further demonstrated a marked reduction in intracellular Spike_LV_-associated fluorescence in both antibody-treated groups **(Fig. 5 Panel B: e-h)**, with the anti-mRBD antibody displaying a neutralisation profile comparable to that of the anti-WT RBD antibody.

### Generation of r*L. lactis* expressing surface-displayed WT-RBD and mRBD

Electrotransformed *L. lactis* NZ9000 cells harboring the recombinant expression plasmids were initially screened by colony PCR using colonies recovered on antibiotic-containing GM17 selective agar plates. Positive transformants were subsequently subjected to sequence verification, which confirmed the presence of expression cassettes encoding either the WT RBD or the mRBD. In both constructs, the RBD sequence was cloned in-frame downstream of the nisin-inducible promoter (PnisA) and the SP_USP45_ secretion signal peptide at the N-terminus, while the *S*.*pyogenes* M6 cell-wall anchoring motif (cwaM6) was fused to the C-terminus to facilitate surface display of the recombinant antigen **(Fig. 6 Panel A: a-b)**.

**Figure 6.**
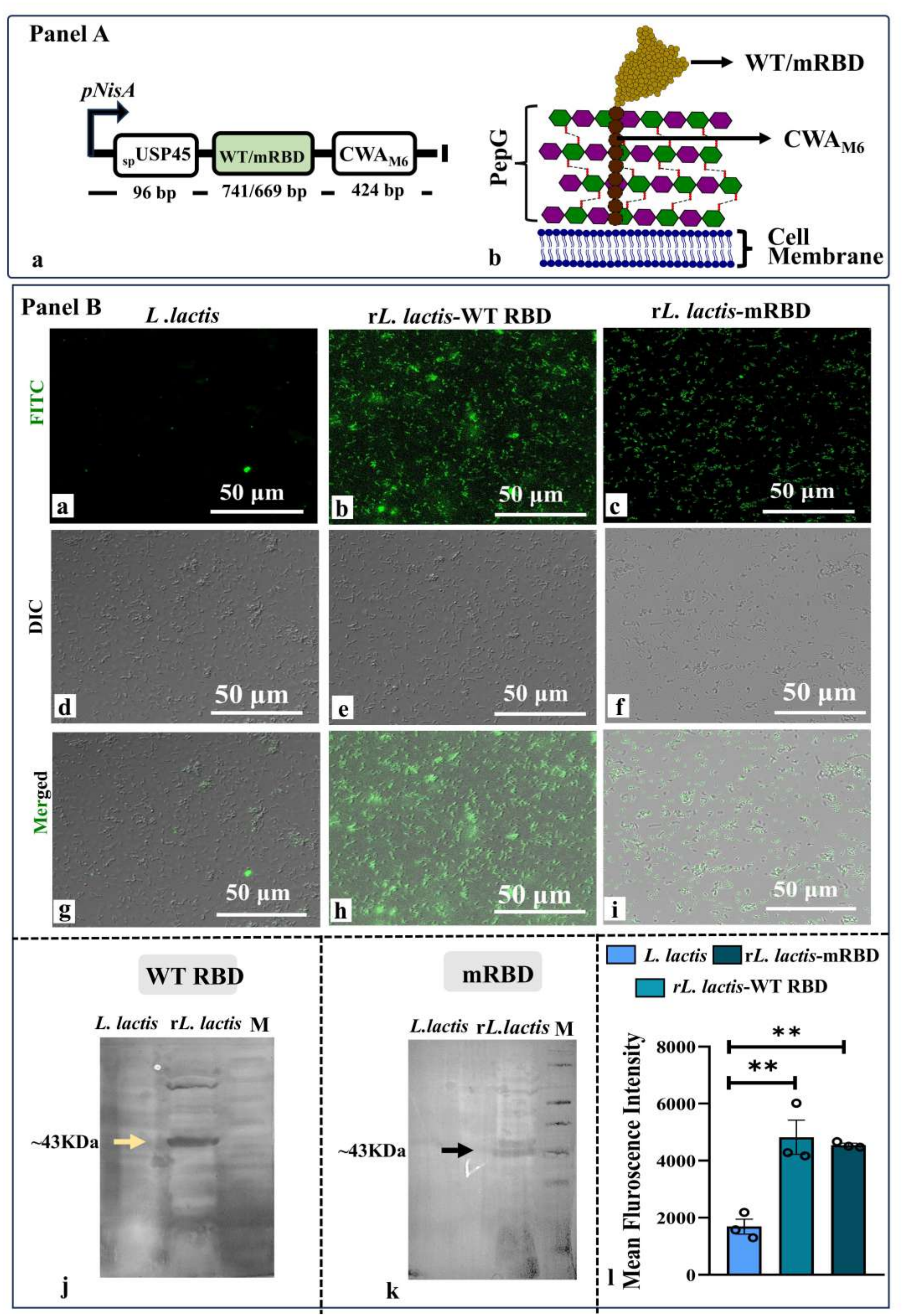
**Panel A: Designing of bioengineered r*L. lactis* surface expressing WT RBD and mRBD proteins and *in vitro* validation.** Schematic of the plasmid construct and subcellular localization of WT/mRBD protein expressed by nisin-induced r*L. lactis*. The WT/mRBD sequence was cloned under the control of the nisin-inducible promoter (P_nisA_) and fused to the signal peptide (SP) of USP45 (_SP_USP45) and the M6 cell wall anchoring domain (CWA_M6_) for surface localization. **(a)**. Conceptual illustration of surface anchoring of the RBD-M6 fusion protein on *L. lactis*. The M6 signal peptide of the CWA domain facilitates attachment of the RBD to the bacterial cell wall, positioning the antigen externally for interaction with the host environment **(b). Panel B: Validation of the WT RBD and mRBD protein expression on r*L. lactis* surface**. Confocal microscopy validation of RBD surface localization. Control *L. lactis* shows minimal background signal **(a)**, whereas WT RBD-r*L. lactis* and mRBD-r*L. lactis* exhibits strong FITC fluorescence on the bacterial surface **(b**,**c)**. Differential interference contrast (DIC) **(d-f)** and merged images confirm the spatial localization of the antigen **(g-i)**. Scale bars: 50 μm. Western blot analysis confirming expression of WT RBD-M6 fusion protein **(j)** and mRBD-M6 fusion protein **(k)** in *rL. lactis*. A distinct band is observed at the expected molecular weight (∼43 kDa) and is absent in control lysates. Quantitative analysis of surface expression by flow cytometry. Mean fluorescence intensity (MFI) of FITC-labelled anti-RBD staining shows significantly increased fluorescence signal in WT RBD-r*L. lactis* and mRBD-r*L. compared to WT L. lactis, indicating expression of the target protein on* the bacterial surface **(l)**. Statistical significance is indicated (*p ≤ 0.05, **p ≤ 0.01, ***p ≤ 0.001; ns, not significant)

### Surface expression of WT or mRBD by r*L. lactis* cells was confirmed

The inducibility of the r*L. lactis* strains was evaluated following nisin induction at the optimized concentration (15 ng/mL). Confocal microscopy revealed strong fluorescence signals distributed across the bacterial surface in both WT-RBD-*L. lactis* and mRBD-*L. lactis* cells, in contrast, to negligible background fluorescence in WT empty *L. lactis* cells, indicating robust antibody binding and the successful surface display of the recombinant antigens **(Fig. 6 Panel B: a-i)**.

To confirm expression of the recombinant WT-RBD and mRBD proteins, nisin-induced *L. lactis* cultures were subjected to Western blot analysis using anti-RBD antibodies. Immunoblotting detected a distinct protein band corresponding to the expected size of the RBD-cwaM6 fusion protein (∼43 kDa) in the induced recombinant strains, whereas no corresponding band was observed in the vector control strain **(Fig. 6 Panel B: j-k)**. These results confirm the successful expression of both WT-RBD and mRBD fusion proteins in recombinant *L. lactis*.

These observations were additionally validated by flow cytometric analysis. Both WT-RBD-*L. lactis* and mRBD-*L. lactis* populations exhibited a pronounced rightward shift in FITC fluorescence intensity relative to the control strain. Quantitative analysis demonstrated significantly higher mean fluorescence intensity (MFI) for the recombinant strains compared with WT *L. lactis* by flow cytometry, confirming efficient surface expression of both RBD variants **(Fig. 6 Panel B: l)**.

Taken together, these findings confirm the successful anchoring and surface presentation of both WT-RBD and mRBD on *L. lactis* cell wall, validating the suitability of the platform for mucosal antigen delivery.

### r*L*.*lactis* surface-displaying WT-RBD or mRBD exhibits specific binding to ACE2-expressing cells (HEK293T-ACE2)

To evaluate whether the surface-displayed recombinant WT-RBD and mRBD proteins retained their native receptor-binding functionality, standard adhesion-invasion binding assays were performed in HEK293T-ACE2 cells. Following co-incubation with r*L. lactis* strains, bacterial attachment to mammalian cells was assessed by CFU counting, confocal microscopy, and flow cytometry.

WT RBD-*L. lactis* and mRBD-*L. lactis* exhibited significantly greater cell association with HEK293T-ACE2 cells than WT *L. lactis*, as evidenced by higher recovered bacterial CFU counts following the adhesion and invasion assay **(Fig. 7 Panel B: a)**. Similarly, following elimination of extracellular bacteria by ampicillin treatment, intracellular CFU quantification also demonstrated significantly enhanced invasion by both recombinant strains compared with the WT *L. lactis* **(Fig. 7 Panel B: c)**. No significant differences were observed between WT RBD-*L. lactis* and mRBD-*L. lactis*, indicating that incorporation of the mutation-informed RBD did not compromise the adhesive or invasive capacity of the recombinant bacteria.

**Figure 7.**
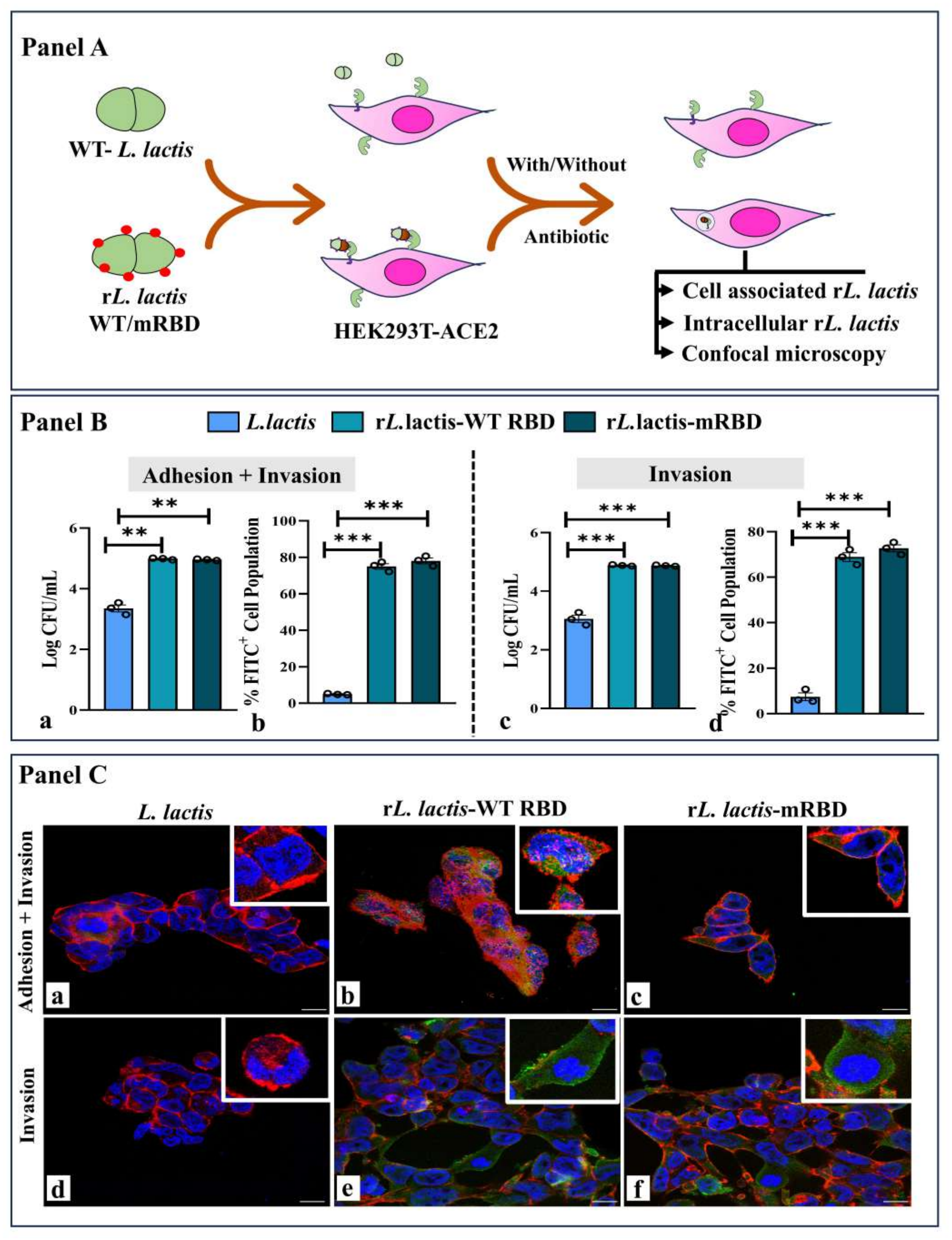
Functional evaluation of adhesion and invasion of WT and mRBD-expressing r*L. lactis* in HEK293T-ACE2 cells. **Panel A:** Schematic of the r*L*.*lactis* cell adhesion and invasion assay. Monolayers of HEK293T-ACE2 cells were incubated with WT RBD-r*L. lactis* or mRBD-r*L. lactis* for 3 h, followed by washing to remove non-adherent r*L*.*lactis*. For invasion assays, cells were treated with ampicillin (100 μg/mL) for 2 h to eliminate extracellular bacteria. Next, cell-associated bacteria were enumerated (CFU/mL) after cell lysis, while intact cells were subjected to flow cytometry and confocal microscopy to assess bacterial colocalization. **Panel B:** Bacterial cell-associated HEK293T-ACE2 cells (adhesion +invasion or invasion only) were quantified by lysing infected cells and plating the lysates on **M17** agar plates supplemented with 20 μg/mL chloramphenicol. Total bacterial colonies were enumerated as log CFU/mL. WT RBD-*L. lactis* **(a)** and mRBD-r*L. lactis* **(c)** showed significantly higher adhesion and invasion than the control WT *L. lactis*, demonstrating RBD-mediated interaction with ACE2-expressing host cells. Flow cytometric analysis of bacterial cells associated with HEK293T-ACE2 cells suggests significant enhancement of MFU when incubated with either WT RBD-r*L. lactis* **(b) or** mRBD-r*L. lactis* **(d)** compared to WT *L. lactis* control. Statistical significance is indicated (*p ≤ 0.05, **p ≤ 0.01, ***p ≤ 0.001; ns, not significant) **Panel C: C**onfocal microscopy images of HEK293T-ACE2 cells co-incubated with recombinant *L. lactis* show enhanced association of WT RBD-r*L. lactis* **(b-e)** and mRBD-r*L. lactis* **(c-f)** with host cells, as indicated by strong FITC fluorescence. In contrast, the control WT *L. lactis* **(a-d)** displayed minimal adhesion and invasion. Insets represent higher-magnification views of bacterial localization. Nuclei are stained with DAPI (blue), and cytoskeletal/cell boundaries are visualized by Phalloidin staining (red). Scale bars: 10 µM.

Flow cytometric analysis of infected HEK293T-ACE2 cells further validated these findings. A marked increase in FITC-positive cell populations was observed in cells incubated with WT RBD- and mRBD-r*L. lactis* compared to controls, indicating successful internalisation. The invasion efficiency of mRBD-*L. lactis* was comparable to that of WT RBD-*L. lactis*, demonstrating that incorporation of evolution-informed mutations does not impair ACE2-dependent host cell entry **(Fig. 7 Panel B: b**,**d)**.

The confocal microscopy also demonstrated a marked bacterial association with host cells for both r*L. lactis*, expressing either WT RBD or mRBD, visualised as FITC-positive bacterial clusters **(Fig. 7 Panel B: b-c, e-f)**. In contrast, non-recombinant WT *L. lactis* showed minimal adhesion, indicating that bacterial attachment was mediated specifically by RBD-ACE2 interactions **(Fig. 7 Panel B: a**,**d)**.

These results thus establish that both mRBD surface-expressed on *L. lactis* retain functional ACE2 binding, supporting adhesion and invasion of ACE2-expressing host cells at levels comparable to WT RBD-*L*.*lactis*. By preserving receptor engagement while incorporating mutation-tolerant design principles, the mRBD-*L. lactis* construct represents a functionally competent candidate for downstream mucosal immunisation and immune-profiling studies.

### Persistence and recovery of recombinant *L. lactis* following immunization

To assess bacterial persistence and transit through the gastrointestinal tract and to ensure effective mucosal delivery, faecal samples were collected on day 16 post-immunisation and plated on selective media. Viable colonies corresponding to WT RBD-*L. lactis* and mRBD-*L. lactis* were successfully recovered from faecal samples, whereas no colonies were detected in PBS-treated or non-recombinant *L. lactis* control groups **(Fig. 8 Panel B: a)**. Colony PCR performed using RBD-specific primers confirmed the presence of the respective RBD inserts in representative colonies recovered from both WT RBD-*L. lactis* and mRBD-*L. lactis* groups, whereas no amplification was observed in the WT *L. lactis* or PBS groups **(Fig. 8 Panel B: b)**. Quantitative CFU analysis demonstrated comparable recovery levels for both recombinant strains, confirming that surface expression of either WT or mRBD did not compromise bacterial viability or gastrointestinal passage. This observation supports the feasibility of repeated oral dosing and sustained antigen exposure using the LAB-based delivery system **(Fig. 8 Panel B: c)**.

**Figure 8.**
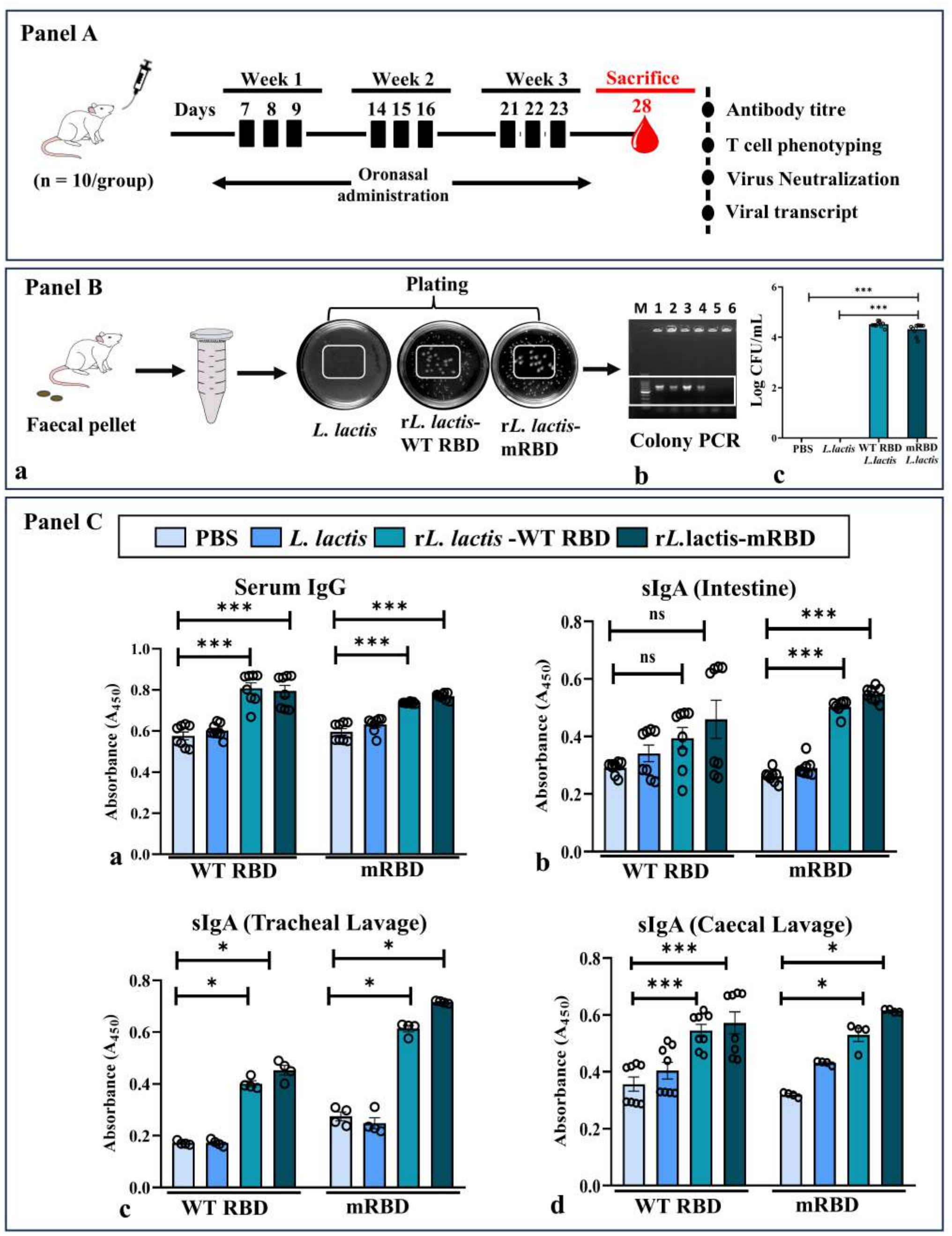
*In vivo* immunization of BALB/c mice and evaluation of systemic and mucosal immune responses induced by recombinant *L. lactis*. **Panel A:** Schematic of the immunization schedule for BALB/c mice administered r*L. lactis* expressing either WT-RBD or mRBD via the oro-nasal route. Animals received three sequential immunizations at weekly intervals, followed by sacrifice on day 28. Samples collected included fresh fecal pellets, serum, tracheal, small intestinal, and caecal lavages for assessing plasmid integrity, antibody responses, T cell phenotypes, viral copy number, histopathological analysis, and neutralisation capacity. **Panel B:** Recovery of r*L. lactis* from fecal samples collected immunised mice. Colony PCR using RBD-specific primers confirms the stability of the plasmid during gut passage of r*L. lactis*. **Panel C: Evaluation of antigen-specific antibody responses by indirect ELISA**. Serum IgG **(a)** and mucosal sIgA levels in the small intestine (b), Tracheal lavages (c), and caecal lavages (d) were measured against recombinant purified WT RBD and mRBD proteins. Mice immunized with r*L. lactis* expressing WT RBD or mRBD showed significantly higher antibody responses than PBS and vector-only controls. Statistical significance is indicated (*p ≤ 0.05, **p ≤ 0.01, ***p ≤ 0.001; ns, non-significant).

### Induction of systemic and mucosal antibody responses following oral immunization

To evaluate the humoral immune responses elicited by recombinant *L. lactis* expressing either WT-RBD or mRBD, antigen-specific IgG levels in serum and secretory IgA (sIgA) levels in mucosal lavage samples were assessed by indirect ELISA using the corresponding recombinant antigens (WT RBD or mRBD). Mice immunized with r*L. lactis* expressing either WT-RBD or mRBD exhibited significantly elevated antigen-specific antibody responses (IgG or sIgA) compared to the PBS and vector-only (*L. lactis*) groups (**Fig. 8 Panel C: a-d)**. These findings indicate that mucosal delivery of RBD-expressing *L. lactis* effectively stimulates both systemic and mucosal humoral immunity, with strong induction of local secretory antibody responses at the mucosal sites.

### Immunophenotyping of T-cell subsets following r*L. lactis* immunization

Flow cytometric analysis was performed to quantify CD4^+^ and CD8^+^ T-cell populations in splenocytes and lung lymphocytes. In splenic samples, a significant expansion of CD4^+^ T-cell populations was observed in both groups that received either r*L. lactis-*WT RBD or r*L. lactis-*mRBD compared to control groups (received either PBS or WT *L*.*lactis*) (**Fig. 9 Panel A: a)**. However, in terms of CD8^+^ T-cells, no such changes could be observed (**Fig. 9 Panel A: b)**.

**Figure 9.**
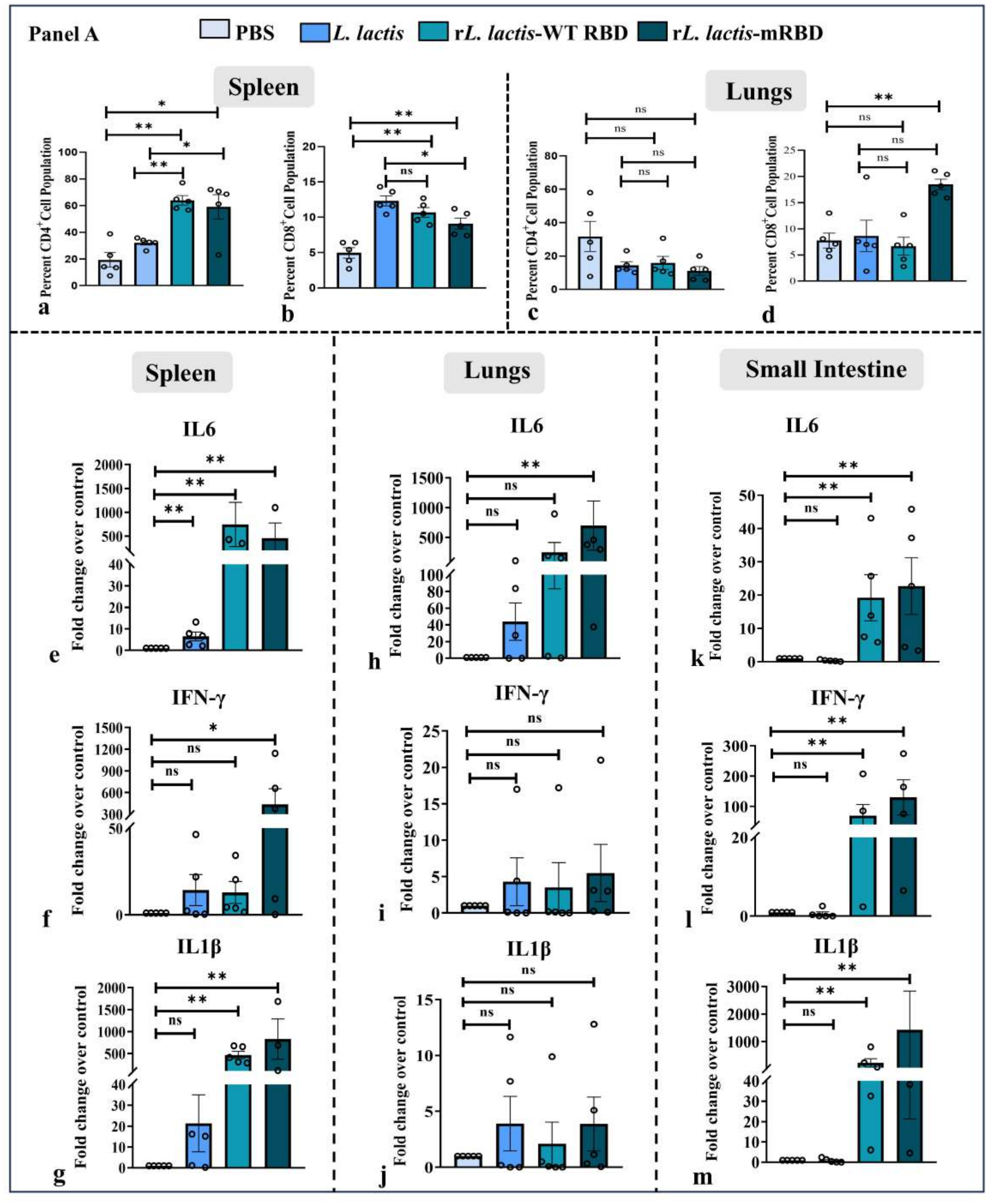
Cellular immune responses in mice immunised with r*L. lactis*. **Panel A:** Flow cytometric analysis of splenic T-cell populations reveals increased CD4^+^ T-cell phenotypes in animals administered r*L. lactis* expressing either WT RBD or mRBD groups compared with control animals (received either PBS or WT-*L. lactis*). In CD8^+^ T-cell populations, we observed moderate variation across groups (a, **b)**. Flow cytometric analysis of lung T-cell populations showed no noticeable difference in CD4^+^ T-cell frequencies **(c)** across groups (ns), whereas CD8^+^ T-cell populations were significantly elevated in the mRBD-r*L. lactis* group **(d)** compared to other groups. Pro-inflammatory cytokine gene expression profiling in spleen **(e-g)**, lungs **(h-j)**, and small intestinal tissues **(k-m)** was measured by RT-qPCR. Fold-change expression levels of IL-6, IFN-γ, and IL-1β are shown relative to PBS controls. Both WT RBD-r*L. lactis* and mRBD-r*L. lactis* induce significant upregulation of cytokines across tissues, with the mRBD group exhibiting consistently higher expression. Statistical significance is indicated (*p ≤ 0.05, **p ≤ 0.01, ***p ≤ 0.001; ns, non-significant).

On the other hand, when the total lung T (CD3^+^) cell population were analysed, we observed no changes in the CD4^+^ T cell population (**Fig. 9 Panel A: c)**. However, a significant enrichment of CD8^+^ T-cell populations was noted in the mRBD-*L. lactis*-immunised group (**Fig. 9 Panel A: d)**. This selective increase in CD8^+^ T cell frequencies at the mucosal site of administration suggests an enhanced recruitment and/or retention of effector CD8^+^ T cells following immunisation with the mRBD, indicating effective induction of localized cellular immunity in the lung.

### Cytokine gene expression profile reveals balanced mucosal and systemic immune activation

To evaluate the effect of immunisation at the cellular level, we assessed the cytokine gene expression level in different tissue samples (spleens, lungs, and small intestines) collected from the immunised mice by RT-qPCR. Fold changes of key cytokines and immunoregulatory genes were calculated relative to GAPDH-normalised expression in tissue samples from the control group that received only PBS.

#### Spleen

In the spleen, r*L. lactis* expressing either WT-RBD or mRBD induced significantly elevated expression of pro-inflammatory (IL-6 and IL-1β) cytokines. Further, the mice immunized with r*L. lactis*-mRBD exhibited markedly increased IFN-γ expression, whereas no significant increase was observed in the r*L. lactis*-WT-RBD group. These results suggest that mRBD elicits a more robust immune response, with enhanced IFN-γ-mediated cellular immunity compared to r*L*.*lactis*-WT-RBD immunisation (**Fig. 9 Panel A: e-g)**.

#### Lungs

In the lungs, both empty *L. lactis* and r*L. lactis* induced modest IL-6 expression, while IFN-γ and IL-1β remained unchanged. The mild IL-6 induction by empty *L. lactis* may reflect vector-associated innate immune stimulation, whereas the enhanced IL-6 response in recombinant groups indicates that RBD expression promoted a stronger mucosal immune response, with mRBD showing a modest advantage over WT-RBD (**Fig. 9 Panel A: h-j)**.

#### Small intestine

Both WT-RBD- and mRBD-expressing recombinant *L. lactis* significantly increased pro-inflammatory (IL-6, IFNγ, and IL-1β) cytokine expression, with mRBD generally inducing higher levels than WT-RBD. This indicates activation of gut-associated lymphoid tissues and local mucosal immune responses, although cytokine induction was lower than that observed in the spleen and lungs (**Fig. 9 Panel A: k-m)**.

This data thus demonstrates that r*L. lactis*-mediated delivery of RBD antigens promotes immune activation across systemic and mucosal compartments. The mRBD-*L*.*lactis* consistently elicited stronger cytokine transcriptional responses than the WT-RBD construct, suggesting that the mutation-informed RBD design possesses enhanced immunogenic potential.

### Histopathological assessment of lungs and intestine of immunized mice

#### Lungs

In both the control groups (administered with either PBS or WT *L. lactis*), lung sections showed largely preserved pulmonary architecture, with well-defined alveolar spaces and relatively thin interalveolar septa. Bronchiolar structures and their lining epithelium were intact. Occasional focal thickening of the alveolar septa and mild vascular congestion were observed; however, there was no marked inflammatory cell infiltration, hemorrhage, or extensive disruption of alveolar architecture (**Fig. 10 Panel A: a-b**,**e)**. In contrast, in the mice that received r*L. lactis* expressing WT-RBD or mRBD, the interalveolar septa were thickened and exhibited increased cellularity, accompanied by narrowing of adjacent alveolar spaces. In addition, focal vascular congestion and disruption of the normal alveolar arrangement were also observed. Peribronchial and perivascular inflammatory reactions, along with interstitial inflammatory changes, were more prominent in these animals (**Fig. 10, Panel A: c, e**). However, such changes were milder in r*L. lactis*-mRBD-treated group compared to WT-RBD (**Fig. 10 Panel A: d**,**e**).

**Figure 10.**
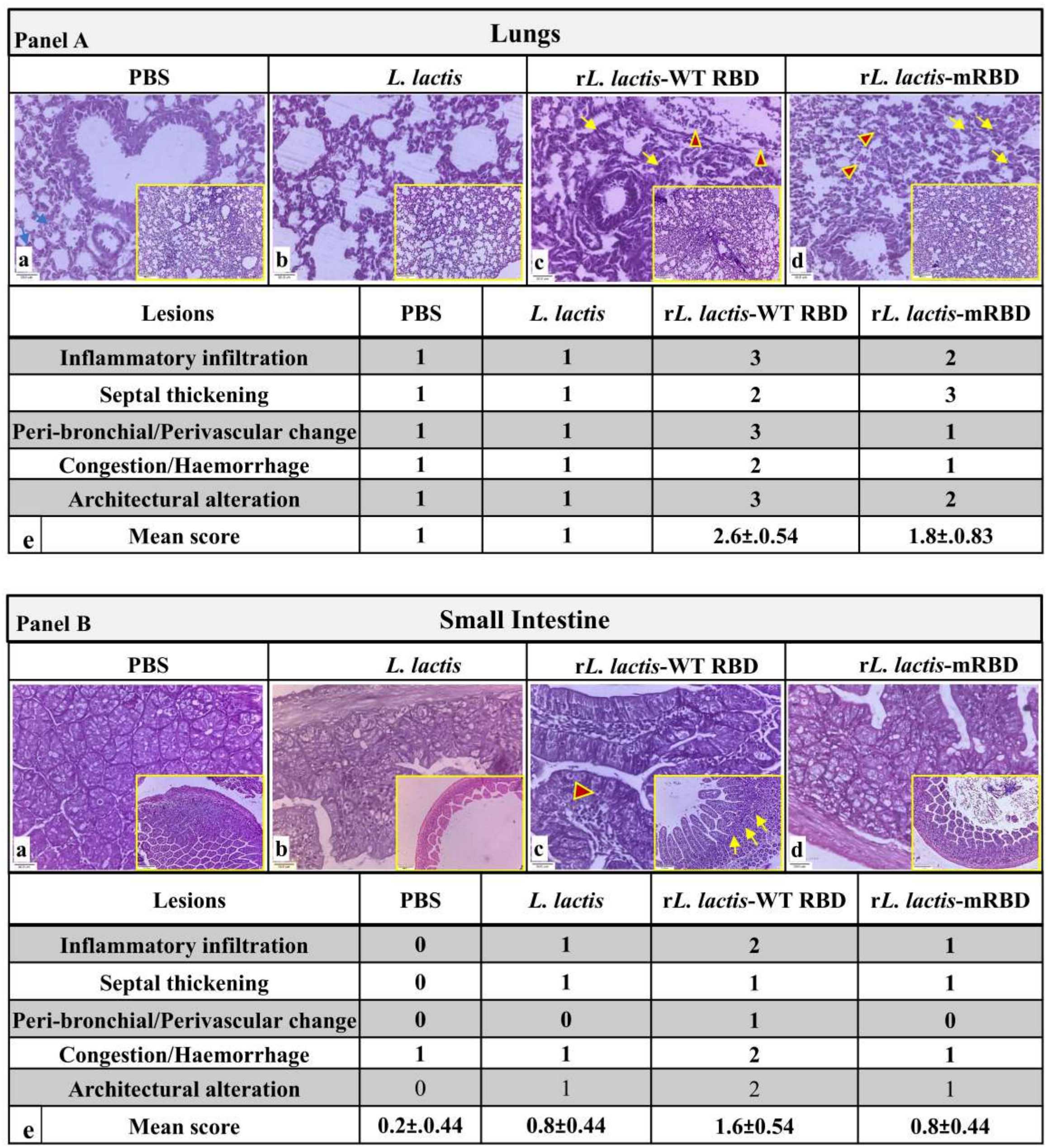
Histopathological analysis of lung and intestinal (ileum) tissue. **Panel A (Lungs):** Mice administered PBS **(a)** or WT *L*.*lactis* **(b)** showed largely preserved alveolar architecture with minimal focal interstitial cellularity. Mice from the WT-RBD group showed moderate-to-marked interstitial and peribronchial/perivascular inflammatory cell accumulation (arrowhead), thickening of alveolar septa (arrow), with focal alteration of pulmonary architecture **(c)**. Mice received r*L*.*lactis* expressing mRBD, showing milder changes than the WT-RBD group, consisting predominantly of mild-to-moderate interstitial cellularity and septal thickening with better preservation of alveolar architecture **(d)**. For semi-quantitative assessment (lesion scoring) of lung tissue, five parameters were considered: (i) inflammatory cell infiltration, (ii) alveolar/interstitial septal thickening, (iii) vascular/peribronchial inflammation, (iv) congestion/hemorrhage and (v) loss or distortion of alveolar architecture. Each parameter was scored on a scale of 0-4, where 0 = absent/normal, 1 = minimal, 2 = mild, 3 = moderate, and 4 = severe **(e)**. **Panel B (Intestine):** In the intestine, mice from the PBS or WT *L*.*lactis*-administered groups exhibited minimal histopathological alterations **(a, b)**, mice from the WT-RBD group showed the most conspicuous changes, with increased mucosal inflammatory cellularity (arrowhead) and mild-to-moderate distortion of glandular/crypt architecture (arrow) **(c);** mice from the mRBD group demonstrated milder alterations with better preservation of the intestinal mucosa **(d)**. For semi-quantitative assessment of small-intestinal lesions, five parameters were evaluated: (i) mucosal inflammatory cell infiltration, (ii) crypt/glandular architectural distortion, (iii) epithelial degeneration, (iv) lamina propria thickening/cellularity, and (v) mucosal structural disruption. Each parameter was scored on a scale of 0-4, where 0 = absent/normal, 1 = minimal, 2 = mild, 3 = moderate, and 4 = severe **(e)**.

#### Small Intestine

Control animals showed preserved intestinal architecture with intact mucosa, glands, and crypts, without significant epithelial damage or inflammation. WT-*L. lactis* caused only mild focal mucosal irregularity and minimal-to-mild lamina propria infiltration. The r*L. lactis*-WT-RBD group showed more evident mucosal changes, including increased lamina propria cellularity, mild-to-moderate inflammatory infiltration, focal mucosal thickening, and some crypt/glandular distortion, although the epithelium remained largely intact without extensive necrosis or crypt destruction. In contrast, the r*L. lactis*-mRBD group exhibited largely preserved intestinal architecture with only mild focal cellularity and minimal-to-mild inflammation, with fewer alterations than the WT-RBD group and findings broadly comparable to the PBS and WT-*L. lactis* groups **(Fig. 10 Panel B: a-e)**.

### Neutralizing activity of systemic IgG and mucosal sIgA against WT-Spike_**LV**_

The neutralising capacity of systemic (serum IgG) and mucosal (lavage sIgA) antibodies elicited by WT RBD-*L. lactis* and mRBD-*L. lactis* immunisation was first evaluated using the WT Spike_LV_ neutralisation assay in HEK293T-ACE2 cells. Serum from mice immunised with mRBD-*L. lactis* conferred significantly greater protection against Spike_LV_ infection than serum from the WT RBD-*L. lactis* group, indicating enhanced systemic neutralising activity **(Fig. 11 Panel B: a)**. In contrast, small intestinal, tracheal, and caecal lavage samples from the WT RBD-*L. lactis* and mRBD-*L. lactis* groups exhibited comparable levels of protection, suggesting that both immunisation strategies elicited effective mucosal neutralising antibodies **(Fig. 11 Panel: b-d)**.

**Figure 11.**
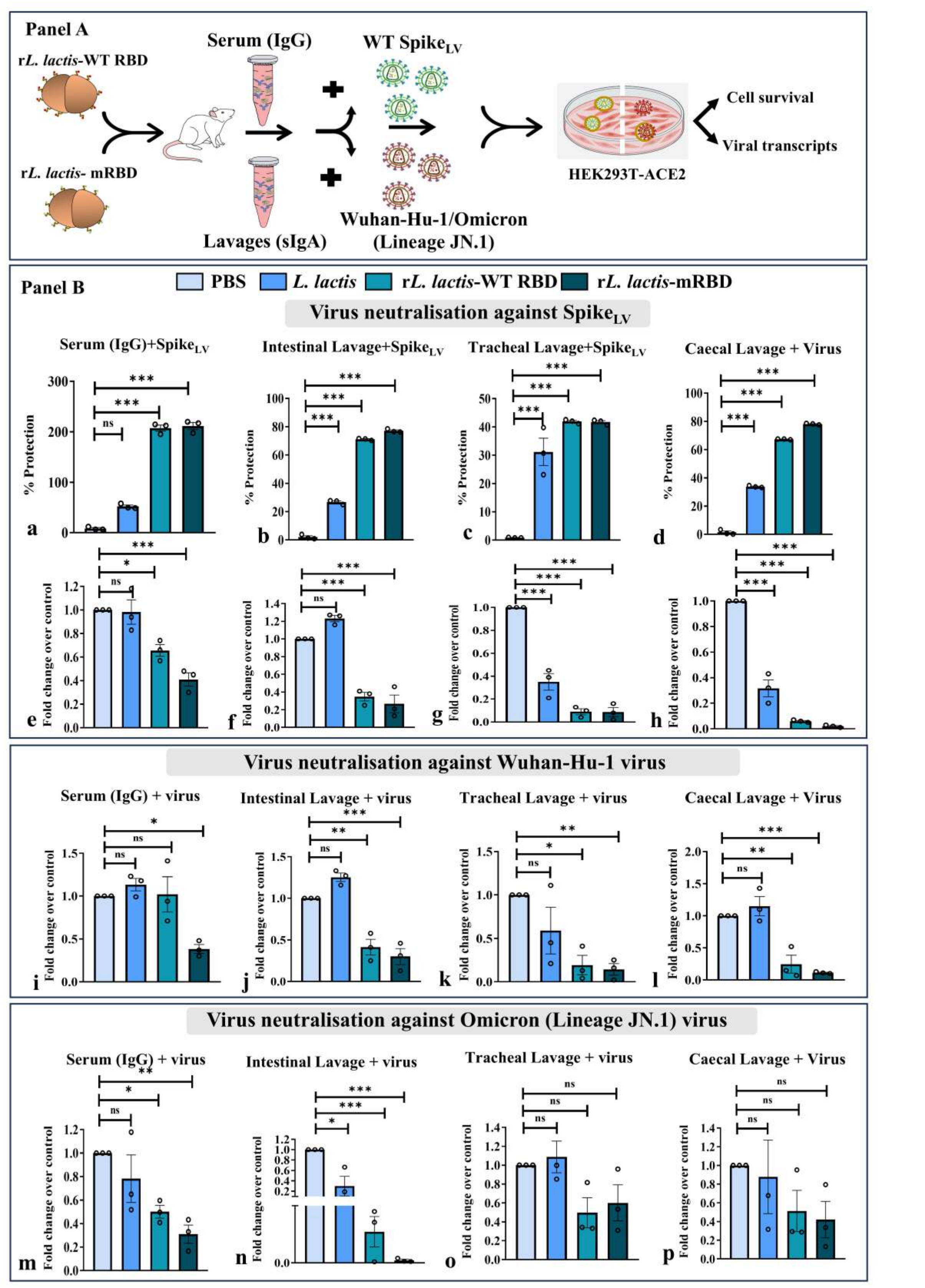
*In vitro* neutralizing activity of antibodies from immunized mice against pseudotyped Spike lentivirus (Spike_LV_) as well as ancestral SARS-CoV-2 (Wuhan-Hu-1) and Omicron-hCoV-19/USA/New York/PV96109/2023) ***Panel A:*** Schematic showing the format for neutralization assay against Spike_LV_ and SARS-CoV-2 by serum (IgG) and intestinal lavages (sIgA). ***Panel B:*** Pseudovirus neutralization assay (PVNA) showing percentage protection of HEK293T-ACE2 cells following incubation with serum **(a)** and mucosal lavage samples of small intestine **(b)**, trachea **(c)**, and caeca **(d)** from immunized mice. Samples from animals that received r*L. lactis* expressing WT RBD or mRBD demonstrate significantly higher protection of HEK293T-ACE2 cells compared to PBS or vector control (received WT *L. lactis*). Quantification of RBD gene transcript levels following Spike_LV_ neutralization, expressed as fold change relative to virus control. Serum **(e)** and mucosal lavage samples of the small intestine (f), trachea (g), and caecum (h) from immunized mice show marked reductions in viral transcript, with a significant reduction observed in the mRBD-r*L. lactis* group. Neutralization of SARS-CoV-2 virus strains Wuhan-Hu-1 **(i-l)** and Omicron-hCoV-19/USA/New York/PV96109/2023 **(m-p)** in VeroE6 TMPRSS2 T2A ACE2-expressing cells shows a modest reduction of viral replication, exhibited by a marked decrease in viral transcripts in samples collected from mice that received r*L*.*lactis* expressing mRBD, confirming functional relevance of the mutation-informed antigen design in conferring *in vitro* immunoprotection. Viral inhibition is expressed as log fold change relative to control following treatment with serum **(i**,**m)** and mucosal lavage samples of small intestinal **(j**,**n)**, tracheal **(k**,**o)**, and caecal **(l**,**p)** from immunized mice. Each bar represents the mean ± SE of three independent pooled samples of all eight mice (n = 3). Asterisks (*) denote statistically significant differences between vaccinated and control groups (***p ≤ 0.001; **p ≤ 0.01; *p≤ 0.05; ns, non-significant).

Consistent with the protection assay, RT-qPCR quantification of intracellular RBD transcripts showed a marked reduction in viral transcript levels following neutralisation with both serum and mucosal samples relative to the control groups **(Fig. 11 Panel B: e-h)**. The serum IgG samples from the mRBD-*L. lactis* immunized group showed the greatest reduction in intracellular viral transcripts, whereas transcript levels following neutralisation with the mucosal lavage samples were significantly reduced in both r*L. lactis* groups compared to the control groups.

### *In vitro* neutralisation of SARS-CoV-2 (Wuhan-Hu-1) and hCoV-19/USA/New York/PV96109/2023 (Lineage JN.1; Omicron Variant)

To validate the neutralising activity observed in the Spike_LV_ assay, serum and mucosal lavage samples were subsequently evaluated against live SARS-CoV-2 (Wuhan-Hu-1) and isolate hCoV-19/USA/New York/PV96109/2023 (Lineage JN.1; Omicron Variant) in a BSL-3 facility using VeroE6 TMPRSS2 T2A ACE2 cells. Viral inhibition was assessed by RT-qPCR quantification of intracellular viral transcripts following antibody-mediated neutralisation. In the Wuhan-Hu-1 virus neutralization assay, serum from the mRBD-*L. lactis* group produced a greater reduction in viral transcript levels than serum from the WT RBD-*L. lactis* group **(Fig. 11 Panel B: i)**. Similarly, neutralisation with small intestinal, tracheal, and caecal lavage samples resulted in reduced viral transcript levels in both r*L*.*lactis* groups, with no significant differences observed between WT RBD-*L. lactis* and mRBD-*L. lactis* groups **(Fig. 11 Panel B: j-l)**. Also, in the hCoV-19/USA/New York/PV96109/2023 (Lineage JN.1; Omicron Variant) virus neutralization assay, a similar trend was observed in the serum (**Fig. 11 Panel B: m)** and lavage (**Fig. 11 Panel B: n-p)** samples from both r*L*.*lactis* groups, resulting in lower virus transcript levels as compared to the controls. These findings thus collectively demonstrate the cross-protectivity and functional neutralizing activity of both systemic and mucosal antibodies against SARS-CoV-2, highlighting the potential of r*L. lactis* expressing mRBD to restrict viral entry and early-stage infection at both local mucosal surfaces and systemic sites.

## Discussion

Viral evolution is known to ensue and adapt under extreme selective pressure due to their compact genomes, high replication rates, and error-prone RNA replication, leading to continual generation of genetic diversity ^11,12^. Thus, viral surveillance data primarily reflect variants that have survived stringent evolutionary selection rather than the theoretically optimal forms constrained by structural, functional, and immunological requirements. Among these constraints, immune pressure acts as a major selective force, driving viral diversification while balancing immune escape with the preservation of essential biological functions ^11–13^.

During the early phase of the SARS-CoV-2 pandemic, viral evolution appeared largely incremental, with variants like Alpha (α) and Delta (δ) accumulating relatively few amino acid substitutions within the spike RBD, disrupted by the emergence of the Omicron lineage, which demonstrated the accumulation of numerous substitutions within the RBD while retaining efficient ACE2 binding and high transmissibility. This was likely developed through prolonged evolution in immunecompromised hosts or sustained circulation in non-human reservoirs ^6,13,14^.

This evolutionary reality poses a significant challenge for antibody-based countermeasures. Numerous studies have shown that monoclonal antibodies targeting individual epitopes are intrinsically vulnerable to escape, even when directed against conserved regions of the RBD ^15,16^. On the other hand, antibody cocktails partially mitigate this vulnerability by distributing selective pressure across multiple antigenic sites, thereby increasing the mutational barrier to escape ^2,15,17^. However, antibody cocktails remain constrained by ongoing spike evolution, epistatic interactions that can erode multiple components simultaneously, and substantial complexity in manufacturing and deployment ^18^. These limitations warranted the need for alternative strategies that can capture the functional advantages of antibody cocktails, namely breadth and resilience at the level of antigen design rather than *post-hoc* antibody combination.

To this end, in this study, we demonstrated that antibodies raised against individual variants of RBDs, including the α, β, γ, δ, and δ^+^ variant RBDs, exhibited incomplete neutralisation of other divergent spike antigens, whereas an antibody cocktail composed of multiple variant-specific antibodies displayed consistently enhanced neutralization with a broader spectrum of coverage **(Fig. 1 Panel B: n**,**o)**. This observation provides a functional rationale for designing a novel construct that integrates evolutionarily relevant diversity within different RBD variants into a single master antigenic RBD sequence.

For the generation of mRBD, we employed the EPIC-T framework, explicitly integrating multiple design criteria, including evolutionary permissibility, immune escape pressure, and epitope preservation, into a unified antigen optimization strategy. Rather than attempting to predict future variants or reconstruct phylogenetic lineages, EPIC-T synthesizes high-probability mutational states observed across multiple variants, subject to explicit constraints on the immune, structural, and translational systems ^19,20^. The mRBD sequence, thus generated through EPIC-T, does not correspond to any circulating virus, nor does it represent an extrapolation of a specific evolutionary trajectory. Instead, it occupies a biologically plausible region of sequence space defined by recurrent mutations that are both evolutionarily tolerated and immunologically consequential. *In silico* structural analysis of the EPIC-T-informed mRBD sequence revealed close alignment with the WT RBD but substantial divergence from individual RBD-specific VoCs, consistent with the strategic retention of core structural and immunological features alongside the incorporation of key immune-escape-associated substitutions **(Fig. 4 Panel B: d; Fig. S6)** ^2,18^. This balance mirrors the trade-offs inherent in natural viral evolution, where diversification is continually constrained by the requirements of receptor binding, protein stability, and immune recognition ^12^.

In addition, with the central feature of EPIC-T in its explicit treatment of competing evolutionary and immunological objectives, the predictive mutation frequency and antibody escape probability also capture the pressures that generally favor diversification, whereas preservation of predicted B-cell and T-cell epitope sites at the sequence level was enforced via hard thresholds, consistent with the hypothesis that maintaining high-affinity MHC-binding regions supports effective antigen presentation. However, experimental validation of this hypothesis through epitope mapping or T-cell depletion studies is required ^21–23^. The optimisation converged on a corner solution in which epitope preservation (via hard thresholds) was perfectly maintained while escape resistance was maximised, indicating that the data landscape does not impose a fundamental trade-off between these objectives in the RBD antigen design problem. Also, NSGA-II optimisation and threshold-based filtering yielded 94.6% overlap in modification decisions, demonstrating that the underlying data landscape is highly structured and that both approaches converge on similar solutions. The transparency of NSGA-II enables explicit visualization of the trade-off surface (Pareto front), thereby providing greater confidence in the selection rationale than opaque frequency-averaging methods ^7,24^.

This design philosophy aligns with synthetic antigen strategies such as the COBRA platform, initially developed for the influenza virus, in which non-natural antigens positioned centrally within antigenic space elicit broad immune responses ^7,22,24,25^. On the other hand, EPIC-T extends this paradigm by explicitly prioritizing why particular mutations recur, integrating mutation frequency with experimentally derived escape probabilities rather than focusing on how often residues appear in alignments ^26^. This distinction led us to choose the EPIC-T platform to enhance detection of rare but immunologically decisive mutations, a feature particularly relevant to SARS-CoV-2, where immune escape can be driven by a limited number of high-impact substitutions ^15,27^.

After the *in silico* design of mRBD, we evaluated its potential as a cross-protective antigen in a murine model. We hypothesized that a mucosal delivery strategy, rather than systemic administration, would be more suitable for assessing the translational potential of the EPIC-T-designed vaccine construct, because the respiratory mucosa is the primary site of SARS-CoV-2 entry ^28,29^. However, mucosal environments represent several challenges for antigen delivery, including a harsh physiological barrier that leads to antigen instability, premature degradation, inefficient uptake, and variable immune activation, increasing the risk of immunotolerance ^30,31^. To overcome these barriers, we employed a live *L. lactis*-based delivery platform engineered to display the mRBD on its surface. This strategy enables repetitive, particulate antigen presentation while contributing the additional intrinsic adjuvant properties of lactic acid bacteria through engagement of mucosal pattern recognition receptors ^30–32^. To improve the accessibility of local immune cells to *L. lactis*, we generated a recombinant strain expressing mRBD on its cell surface, thereby enabling direct presentation of conformational RBD epitopes and enhancing antigen accessibility to mucosal immune cells, particularly GALT-resident antigen-presenting cells ^30,33^.

To achieve efficient *in vivo* protein expression, we employed the nisin-controlled expression system to enable regulated expression of the target antigen by r*L. lactis* cells, thereby minimizing the metabolic burden on host cells and enhancing the reproducibility of expression ^31,33^. Following bioengineering of r*L. lactis* surface-expressing mRBD, we demonstrated that the expressed protein is functionally active and retains receptor-binding ability, as evidenced by selective adhesion to ACE2-expressing HEK293T cells **(Fig. 7)**. Moreover, we observed epithelial cell association and some internalization of r*L. lactis*, potentially facilitated by interactions between the surface-displayed antigen and ACE2-expressing cells. Given that *L. lactis* is generally considered a non-invasive bacterium, this phenomenon likely reflects transient uptake or receptor-assisted adhesion rather than active bacterial invasion. However, it remains unclear whether the acquisition of an invasive phenotype by a normally non-invasive bacterium directly contributes to immune activation ^34–36^.

Finally, to evaluate the immunogenic potential of recombinant *L. lactis* expressing mRBD, we conducted a comprehensive mucosal immunization study in an inbred mouse model (Balb/c). We show that oro-nasal administration of mRBD-expressing *L. lactis* elicited robust antigen-specific immune responses at both systemic and mucosal sites, including strong induction of serum IgG and local IgA (sIgA) across multiple mucosal compartments. In the context of SARS-CoV-2 infection, sIgA provides the first line of mucosal defense by neutralizing the virus at the respiratory epithelium and preventing viral entry into host cells, whereas IgG mediates systemic protection by blocking viral interaction with the ACE2 receptor and promoting viral clearance through Fc-mediated effector functions ^37,38^. Given that RBD-specific antibodies strongly correlate with SARS-CoV-2 neutralization potency and protective immunity, we hypothesized that the elevated mucosal and systemic antibody responses induced by r*L. lactis -*expressing mRBD may hold significant promise for effective viral neutralization to block receptor engagement and epithelial invasion ^28,29,39^.

Therefore, in subsequent experiments, owing to the unavailability of a humanized mouse model and regulatory constraints, we indirectly assessed the virus-neutralizing capacity of mRBD-specific antibodies through *in vitro* neutralization assays using Spike_LV_ in HEK293T-ACE2 cells and the ancestral Wuhan-Hu-1 strain of SARS-CoV-2 and the Omicron JN.1 in VeroE6 TMPRSS2 T2A ACE2 cells, respectively. The virus neutralization results obtained in the present study demonstrate that immunization with r*L. lactis* expressing mRBD elicited functionally active antibodies that inhibited both Spike-pseudotyped lentivirus and SARS-CoV-2 virus. Moreover, the enhanced virus neutralization mediated by mRBD-specific antibodies, compared with WT-RBD, reinforces the advantages of rationally designed antigen subunits in improving the quality and functional efficacy of vaccine-induced antibody responses. In conclusion, the marked reduction in viral transcripts, together with the enhanced cellular protection contributed by serum IgG and mucosal sIgA, indicates that immunization with mRBD induced robust, functionally effective humoral immunity in both systemic and mucosal compartments. Unlike previous studies that primarily employed strain-specific RBD antigens, we anticipate that the EPIC-T-based vaccine design, which integrates evolutionarily permissible, immune-escape-resistant, and conserved immunogenic determinants into a single broadly protective antigen construct, may provide enhanced cross-variant protection.

To note that, although earlier studies have shown that mucosal IgA exhibits potent neutralizing activity against SARS-CoV-2, often exceeding that of monomeric IgG because of its multimeric nature and enhanced avidity, this distinction was not prominently observed in our study ^38,40^. Nevertheless, we propose that the simultaneous induction of mucosal sIgA and systemic IgG by mRBD-expressing *L. lactis* may represent a promising strategy for effective viral neutralization and prevention of early viral establishment.

Beyond humoral immunity, cellular immune responses play a crucial role in protection against SARS-CoV-2 by promoting durable immune memory, supporting antibody maturation, and eliminating infected cells, thereby contributing to cross-variant protection even when neutralizing antibody responses decline. In the present study, mucosal immunization with mRBD-expressing r*L. lactis* induced significant modulation of both CD4^+^ and CD8^+^ T-cell populations in spleen and lungs, indicating the induction of both systemic and localized cellular immune responses. In splenic lymphocytes, mRBD-*L. lactis* immunization elicited a marked increase in the CD8^+^ T-cell population, together with a moderate elevation in the CD4^+^ T-cell population, suggesting effective helper T-cell activation capable of supporting downstream adaptive immune responses, including B-cell maturation and antibody production. In contrast, the lung lymphocyte analysis revealed a selective enrichment of CD8^+^ T cells in the mRBD-*L. lactis* immunized group, suggesting enhanced recruitment or expansion of effector T-cell populations within the respiratory immune compartment, which could be beneficial for limiting viral infection and spread following respiratory exposure to SARS-CoV-2.This cellular immune profile was further supported by tissue-specific patterns of cytokine expression observed in the spleen, lungs, and small intestine. In splenic tissues, mRBD-*L. lactis* immunization induced robust upregulation of IL-6, IL-1β, and IFN-γ, suggesting the induction of systemic Th1/Th2-type immune response. Similarly, lung tissues showed increased IL-6 expression along with a moderate induction of IFN-γ and IL-1β, indicating active mucosal immune stimulation in the respiratory tract. Although cytokine expression levels in the small intestine were comparatively lower than those observed in splenic and pulmonary tissues, significant upregulation of IL-1β, IL-6, and IFN-γ was still evident in the mRBD-*L. lactis* immunized group, suggesting effective engagement of gut-associated immune compartments following oro-nasal immunization ^41–43^. This integrated immune activation was reflected at the tissue level, as evidenced by histopathological findings in both the lungs and intestinal tissue. Specifically, the control group mice showed largely preserved lung and small intestinal tissue architecture, indicating limited tissue perturbation associated with the oro-nasal administration of the vector control (WT *L. lactis*). In contrast, the animals received r*L. lactis* expressing either WT-RBD or mRBD exhibited more prominent inflammatory and structural changes, particularly in the lungs. The relatively lower histopathological changes observed in mRBD-*L. lactis* immunization may reflect differences in immune recognition associated with its distinct RBD sequence design. For better understanding, we performed a semiquantitative assessment (lesion scoring) based on inflammatory cell infiltration, alveolar/interstitial septal thickening, vascular/peribronchial inflammation, congestion/hemorrhage, loss or distortion of alveolar architecture, crypt/glandular architectural distortion, and lamina propria thickening/cellularity (**Fig. 10**). The lesion scoring suggests the highest scores in mice that received r*L. lactis* expressing WT RBD (Lungs: 2.6; Intestine: 1.6), followed by mRBD (Lungs: 1.8; Intestine: 0.8). The elevated levels of IL-6, IFN-γ, and IL-1β, together with the observed inflammatory histopathological changes following oro-nasal administration of r*L. lactis* expressing WT/mRBD, may indicate activation of both innate and adaptive mucosal immune responses, accompanied by local inflammatory cell recruitment. These findings suggest that the current vaccine modality can elicit a measurable mucosal immune response. However, whether the observed inflammatory changes represent a transient and physiologically appropriate response to vaccination or potentially undesirable immunopathology cannot be determined from these findings alone and warrants in-depth evaluation through longitudinal monitoring and dose-response assessment.

Finally, our *in vitro* neutralization data showed marked neutralizing activity against both SARS-CoV-2 Wuhan-Hu-1 and Spike-pseudotyped lentiviral particles, indicating the presence of functional anti-mRBD antibodies. This neutralization was supported by reduced viral entry and intracellular accumulation of Spike_LV_ particles with improved cell viability, and lower reporter gene expression compared with virus-only controls. Overall, the results confirm effective neutralizing immunity and support the broader protective potential of the immunization strategy against SARS-CoV-2 infection.

In Conclusion, the present study demonstrates that evolution-aware antigen design, when coupled with a biologically appropriate mucosal delivery platform, can generate immunogens that are both evolutionarily informed and immunologically effective. The EPIC-T framework does not seek to predict future variants but instead anticipates evolutionarily accessible antigenic states and evaluates them within a translationally relevant framework. The present study further demonstrates that mucosal delivery of mRBD-expressing recombinant *L. lactis* elicits coordinated humoral and cellular immune responses, supporting its potential as a broadly protective mucosal vaccine platform against SARS-CoV-2 and emerging variants. Although limitations remain, particularly the reliance on available escape datasets and the incomplete modeling of higher-order structural dynamics, the modular nature of the framework allows for the incorporation of emerging data. Future studies should address long-term immune durability, cross-variant protection against newly circulating strains, and evaluation in higher animal models to establish the translational and clinical potential of this vaccine strategy.

## DECLARATIONS

### Ethics statement

All the animal experimental protocols were sanctioned by the Institute Animal Ethics Committee (IAEC), IISER Kolkata, and the procedures were performed following the guidelines of the Committee for Control and Supervision of Experiments on Animals (CCSEA), Department of Animal Husbandry and Dairying, Ministry of Fisheries, Animal Husbandry and Dairying, Government of India. The approval numbers of the rabbit immunization experiment are IISERK/IAEC/AP/2022/97, IISERK/IAEC/AP/2022/97.01, IISERK/IEAC/P-AP/2024/145(P), and IISERK/IAEC/AP/2025/145, and the IAEC approval number of the mice immunisation experiment protocol is IISERK/IAEC/AP/2025/155. The use of recombinant *Lactococcus lactis* for conducting *in vivo* animal studies has been approved by the Institute Biosafety Committee (IBSC) (Approval No. BT/BS/17/409/2010-PID). All BSL-3 work was carried out in accordance with IBSC guidelines. (Approval No. NIBMG_IBSC_Apr2025_6) of BRIC-NIBMG and of RCGM (IBKP UAC no. NATRDSC21236), Govt. of India.

#### Data Availability Statement

The authors confirm that the data supporting the findings of this study are available within the article and its supplementary materials. The optimisation framework implemented for the EPIC-T framework generation is publicly available at https://github.com/psychedelic2007/Sequence_Design/tree/main.

## AUTHOR INFORMATION

**Authors**

**Aparna Varma:** Department of Biological Sciences, Indian Institute of Science Education and Research Kolkata, Mohanpur, Nadia, 741246, West Bengal, India.

**Sandeep Yadav:** Department of Biological Sciences, Indian Institute of Science Education and Research Kolkata, Mohanpur, Nadia, 741246, West Bengal, India.

**Subham Yadav:** Department of Biological Sciences, Indian Institute of Science Education and Research Kolkata, Mohanpur, Nadia, 741246, West Bengal, India.

**Satyam Sangeet:** School of Physics, University of Sydney, Australia.

**Bikram Bhakat:** BRIC-National Institute of Biomedical Genomics (NIBMG), Kalyani, Nadia, PIN: 741251, West Bengal, India.

**Samiran Mondal:** Department of Veterinary Pathology, West Bengal University of Animal and Fishery Sciences, Kolkata, West Bengal, 700037, India.

**Stéphanie Longet**: University of Jean Monnet, Saint-Étienne, 10 Rue Tréfilerie, 42100 Saint-Étienne, France. Centre International de Recherche en Infectiologie, Team GIMAP, Univ Lyon, Université Claude Bernard Lyon 1, Inserm, U1111, CNRS, UMR530, CIC 1408 Vaccinology, F42023 Saint-Étienne, France

**Stéphane Paul:** University of Jean Monnet, Saint-Étienne, 10 Rue Tréfilerie, 42100 Saint-Étienne, France. Centre International de Recherche en Infectiologie, Team GIMAP, Univ Lyon, Université Claude Bernard Lyon 1, Inserm, U1111, CNRS, UMR530, CIC 1408 Vaccinology, F42023 Saint-Étienne, France.

**Anup Mazumder:** BRIC-National Institute of Biomedical Genomics (NIBMG), Kalyani, Nadia, PIN: 741251, West Bengal, India.

**Susmita Roy:** Department of Chemical Sciences, Indian Institute of Science Education and Research Kolkata, Mohanpur, Nadia, 741246, West Bengal, India.

**Amirul Islam Mallick**: Department of Biological Sciences, Indian Institute of Science Education and Research Kolkata, Mohanpur, Nadia, 741246, West Bengal, India.

## CRediT authorship contribution statement

**AV:** Writing - original draft, Writing - review & editing, Methodology, Investigation, Formal analysis, Data curation. **SY:** Writing - review & editing, Methodology, Formal analysis, Data curation. **SuY:** Writing - review & editing, Methodology. **SS:** Writing - review & editing, Methodology, Investigation, Formal analysis, **BB:** Writing - review & editing, Methodology, Investigation, **SM:** Writing - review & editing, performed histopathology experiments and analysis, **SP**: Writing - review & editing **SL:** Writing - review & editing **AM:** Writing - review & editing, Supervision, Resources, **SR:** Writing - review & editing, Conceptualization, **AIM:** Writing - review & editing, Supervision, Resources, Funding acquisition, Conceptualization.

## ACKNOWLEDGMENT

**AV** gratefully acknowledges the Council of Scientific and Industrial Research (CSIR) and the Ministry of Education, Government of India, for fellowship support during the course of this study. **SY** and **SuY** acknowledge IISER Kolkata for Ph.D. fellowship support. The authors sincerely thank Mr. Anu Das, IISER Kolkata Small Animal Facility, for his assistance with the *in vivo* studies, and Mr. Tamal Ghosh, IISER Kolkata, for providing technical support with flow cytometry experiments. **AIM** gratefully acknowledges the Central Instrumentation Facility (CIF), IISER Kolkata, for providing the necessary instrumental support

## Supplementary information

**Table S1:** List of bacterial strains, plasmids, and viral strains used for the study; **Table S2:** List of primers used for performing site-directed mutagenesis of the WT RBD sequence to generate the variant RBD proteins; **Table S3:** List of primers used for RT-qPCR analysis; **Table S4:** SARS-CoV-2 variants considered for the generation of the mutation-informed master RBD sequence (mRBD); **Figure S1:** SARS-CoV-2 Spike Pseudotyped Spike_LV_ transfected HEK293T cells on day 4 post-transfection. Epifluorescence microscopy images of SARS-CoV-2 Spike Pseudotype Lentivirus (Spike_LV_) co-transfected with the Spike_LV_ plasmid system showing ZsGreen fluorescence signals on day 4 post-transfection, confirming successful transfection and expression of the reporter construct. Bright-field, fluorescence, and merged images are shown here, respectively marked (Scale bar: 10 μM). **Figure S2:** Nanoparticle tracking analysis (NTA) of SARS-CoV-2 Spike_LV_. Representative image (a), average size, and concentration of the Spike_LV_ particles. For this, harvested and clarified viral particles were diluted in sterile PBS and analysed using the NanoSight Pro system (Malvern Panalytical). Individual particles were visualized and tracked based on their Brownian motion, and particle size and concentration were calculated using the Stokes-Einstein equation (b). The analysis revealed a mean particle diameter of ∼153 nm and a modal particle size of ∼112.5 nm, with a particle concentration of ∼1.17 × 10□ particles/mL. The D10, D50, and D90 values were 84 nm, 135 nm, and 233 nm, respectively, indicating that the majority of particles were distributed within the expected size range of pseudotyped Spike_LV_ particles (c). **Figure S3:** Generation of a standard for absolute quantification of SARS-CoV-2 RBD gene transcripts by RT-qPCR. Standard curve generated using serial 10-fold serial dilutions of RBD pcDNA 3.1 (-) plasmid harboring the WT RBD gene sequence. Cycle threshold (Ct) values were plotted against the logarithm (base 10) of the corresponding RBD gene copy number, and the resulting standard curve was used for absolute quantification of RBD gene transcripts in Spike_LV_-infected samples and to determine viral transcript copy numbers following antibody-mediated neutralisation assays. **Figure S4:** Top predicted MHC Class I and Class II binding peptides within the SARS-CoV-2 RBD. Representative heatmaps depicting the strongest peptide-HLA interactions identified across selected MHC Class I (a) and MHC Class II (b) alleles using NetMHCpan 4.1 and NetMHCIIpan 4.0, respectively. Peptides were ranked according to their predicted binding affinities (%Rank_EL), and the highest-affinity binders were selected for each allele. The presence of strong binders across multiple HLA alleles demonstrates the broad T-cell epitope coverage within the RBD and supports the incorporation of MHC-binding information into the EPIC-T framework for preservation of immunologically relevant T-cell epitopes during master RBD sequence optimisation. **Figure S5:** Graphs representing MHC binding data and T-cell score. MHC-I score distribution reflecting binding affinity distributed across residues 319-541 of RBD with positional weighting 116 (a). MHC-II score distribution highlighting MHC Class II contributions (b). Combined T-cell epitope score distribution, derived by averaging MHC-I and MHC-II scores and normalized via Min-Max scaling, indicating strong T-cell epitopes (c). Each subpanel presents the probability density as a function of residue position, with shaded regions denoting the threshold where applicable. The distributions illustrate the positional variability and integration of MHC-specific scores, validating the weighting approach and supporting the retention of immunologically significant residues in the master sequence. **Figure S6:** Structural overlap of mRBD with VoC RBDs. Structural superposition of mRBD with Alpha RBD (RMSD: 0.761 Å) (a), Delta RBD (RMSD: 1.488 Å) (b), and Omicron RBD (RMSD: 1.932 Å) (c). **Figure S7:** In silico docking of WT RBD and EPIC-T-derived mRBD with human ACE2 using HADDOCK revealed comparable binding profiles, with WT RBD and mRBD exhibiting HADDOCK scores of -118.2 ± 9.4 and -105.8 ± 8, respectively. Despite minor differences in RMSD and individual energy components, both constructs exhibited favorable electrostatic contributions and comparable buried surface areas, indicating that ACE2-binding competence was preserved following EPIC-T-based mutational integrations. **Figure S8:** Representative flow cytometric gating strategy used for the identification of CD4^+^ and CD8^+^ T-cell populations from splenocytes following mucosal immunisation. Total lymphocytes were first gated based on forward scatter (FSC-A) and side scatter (SSC-A) properties (P1), followed by singlet discrimination using FSC-A versus FSC-H (P2). Live cells were selected by exclusion of 7-AAD-positive events (P3). CD3^+^ T cells were subsequently gated (P4), and CD4^+^ and CD8^+^ T-cell subsets were identified within the CD3^+^ population based on CD4+ (APC-Cy7) and CD8+ (PE) expression. The plots shown are representative of a single mouse from the mRBD-*L. lactis* immunised group; the same gating strategy was applied consistently to all experimental groups. **Figure S9:** Representative flow cytometric gating strategy used for the identification of CD4^+^ and CD8^+^ T-cell populations from lung lymphocytes following mucosal immunisation. Total lung lymphocytes were first gated based on forward scatter (FSC-A) and side scatter (SSC-A) properties (P1), followed by singlet discrimination using FSC-A versus FSC-H (P2). Live cells were selected by exclusion of 7-AAD-positive events (P3). CD3^+^ T cells were subsequently gated (P4), and CD4^+^ and CD8^+^ T-cell subsets were identified within the CD3^+^ population based on CD4+ (APC-Cy7) and CD8+ (PE) expression. The plots shown are representative of a single mouse from the mRBD-*L. lactis* immunised group; the same gating strategy was applied consistently across all experimental groups.

